# Calibrating the saturating-removal model of aging from survival data: exact likelihood, identifiability and intervention effects

**DOI:** 10.64898/2026.12.13.769411

**Authors:** Naveh Raz, Avi Mayo, Uri Alon

## Abstract

The saturating-removal (SR) model describes aging as damage that is produced at a rising rate, removed by a saturating process and perturbed by noise, with death when damage crosses a threshold. It explains the shape of survival curves across species, and is increasingly used to ask which damage process an intervention or a genetic difference changes. Answering that question from survival data needs a fitting method whose errors are known. We describe the methods now used to fit the SR model to survival data, and the evidence for them.

The likelihood is exact: it is obtained by solving the model’s Fokker–Planck equation for the first-passage distribution, and it handles deaths recorded at a finite resolution, censoring, left truncation, a fit window, an external hazard and parameter changes at a given age. A maximum-likelihood calibrator reports each parameter with a profile-likelihood interval, as a value, a bound or no claim. Survival data determine the damage production slope, the noise and the mean removal, but not the saturation constant of removal; we give the reporting rules that follow.

The likelihood agrees with 60-digit arithmetic to 7.4e-06 nats on its hardest rows. In a benchmark of 1,776 synthetic cohorts with known parameters, nominal 95 % intervals for the production slope covered the truth in 617 of 644 cohorts without external deaths or delayed entry; with external deaths or a delayed entry, the variant that models them restored coverage. For comparisons between groups we give a naming rule and its measured error rates: close to nominal for independent individuals, and too permissive when individuals housed together (in cages, vials or plates) are handled by design-effect scaling instead of a simulated threshold. The code, the frozen calibrator versions, the tests and the benchmark records are released with pinned versions, so that studies can cite the exact method they used and readers can recheck the numbers reported here.

## 1 Introduction

Mortality rises with age in a similar way across species, while lifespans differ by orders of magnitude [1, 2]. Stochastic models of damage and death connect these patterns to mechanism [3–6]. The saturating-removal (SR) model is one such model: damage is produced at a rate that rises with age, removed by a process that saturates, and perturbed by noise, and death occurs when damage crosses a threshold [7]. It was introduced to explain senescent-cell dynamics and the Gompertz law in mice [7]. Since then it has been used to explain the incidence of age-related diseases [8], parabiosis experiments [9], the timing of death in *E. coli* [10], interventions that compress morbidity [11], the heritability of human lifespan [12] and aging regimes across species [2].

These studies set the model’s parameters in different ways. Only two of them had measurements of the damage itself [7, 10]; the others relied on survival, incidence or mortality curves, which are available for many species, strains and interventions. The methods that used only such curves had not been standardized or tested thoroughly in the parameter regimes that span a wide range of organisms, or they were very costly to run.

The cross-species study fitted the model to the survival curves of many organisms with a simulation-based likelihood: Langevin simulation of many individuals, a kernel density estimate of the death-time distribution, and Markov-chain Monte Carlo [2, 13]. The main drawback of that approach is its cost, not its answer. In an unpublished comparison on the calibrated organisms of the cross-species study, an earlier and less accurate deterministic method, a least-squares fit of the Fokker–Planck survival curve to the Kaplan–Meier curve, already reproduced the MCMC results: the identifiable parameter combinations agreed to a median of 0.12 decades, and the external hazard fell inside the MCMC’s 95 % interval for 15 of 16 organisms. The fit took about 28 s per survival curve on a laptop, against about 5.5 h on 16 cores for the MCMC. The exact likelihood used here also ranks parameter values like the simulation-based objective (Spearman correlation 0.993 over 23 of 30 points of a synthetic cohort; the objective was minus infinity at the others), at 102 ms per evaluation against 1,171 ms. At the cost of the MCMC, a thorough test of the fitting method, on thousands of synthetic cohorts with known parameters, was not feasible. The simulation-based likelihood is also noisy, and censoring, left truncation, interval-recorded deaths and an external hazard have to be added by hand. Finally, it leaves two practical questions open: which parameters a survival curve actually determines, and how far the reported intervals can be trusted.

Here we describe the methods now used for SR fits, and the evidence for them:

1. an exact likelihood, obtained by solving the Fokker–Planck equation of the model for the first-passage distribution, with an observation model for interval-recorded deaths, censoring, left truncation, a fit window, an external hazard and parameter changes at a given age (Section 3);
2. a maximum-likelihood calibrator with profile-likelihood intervals and explicit claim shapes (a value, a bound or no claim), in four variants (Section 4);
3. what survival data identify and what they do not, and the reporting rules that follow (Section 5);
4. a procedure for asking which parameter differs between two groups, including individuals housed together in cages, vials or plates (Section 6);
5. validation: numerical accuracy against high-precision references and simulation; a benchmark of the calibrator on 2,408 synthetic cohorts with known parameters; and the available evidence on the error rates of the group comparisons (Section 7);
6. open-source software with pinned versions, so that a study can cite the exact method it used (Section 9).

## 2 The saturating-removal model

### Dynamics

Each individual carries a scalar damage level *X*(*t*) *≥* 0 that evolves as

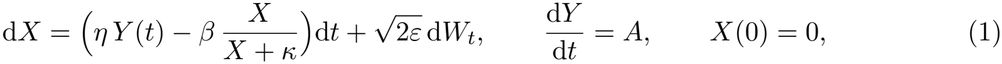

and dies at the first time *X* reaches the threshold *X*_*c*_ [2, 7]. Damage is produced at a rate that rises linearly with age (*η*, the production slope), removed by a saturating process with maximal rate *β* and half-saturation *κ*, and perturbed by white noise of strength *ε*. In an untreated individual *Y* (*t*) = *t* (*A* = 1). An intervention may change *A*, the *DPU (damage production unit) accumulation rate*: it then speeds or slows production only, while removal, noise and time itself are unchanged. An optional age-independent external hazard *h* (a Makeham term [14]) adds deaths that do not pass through *X*.

### Units and the threshold convention

A survival curve is unchanged under *X → X/X*_*c*_ with 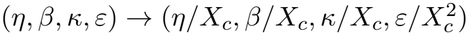, so *X*_*c*_ is not identifiable from survival data and is fixed at *X*_*c*_ = 1; damage is measured in units of the threshold. The fitted parameters are *θ* = (*η, β, ε, κ*), with *η* in units of time^−2^ and *β, ε* in time^−1^. Two derived quantities recur below: the mean removal over damage levels below threshold,

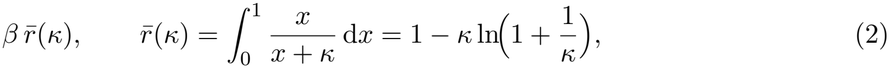

and the ballistic score 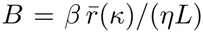, the mean removal capacity relative to production at the lifespan scale *L* [2].

### Time rescaling is not a change of *A*

Speeding up an individual’s whole life by a factor *a, X*_*a*_(*t*) := *X*(*at*), gives 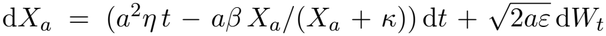, i.e. (*η, β, ε, κ*) *→* (*a*^2^*η, aβ, aε, κ*): every rate changes. We call this *time rescaling*. It is a different hypothesis from a change of *A*, which multiplies only production. A change of *A* that starts at birth is the same as a change of *η* (production *ηAt*); the two differ only when the change starts at an age *t*_0_ *>* 0, where a change of *A* keeps production continuous and changes its slope, whereas a change of *η* makes production jump.

### From data to claims

Figure 1 summarises how the model is fitted to a cohort and what is reported (Sections 3–6).

**Figure 1:**
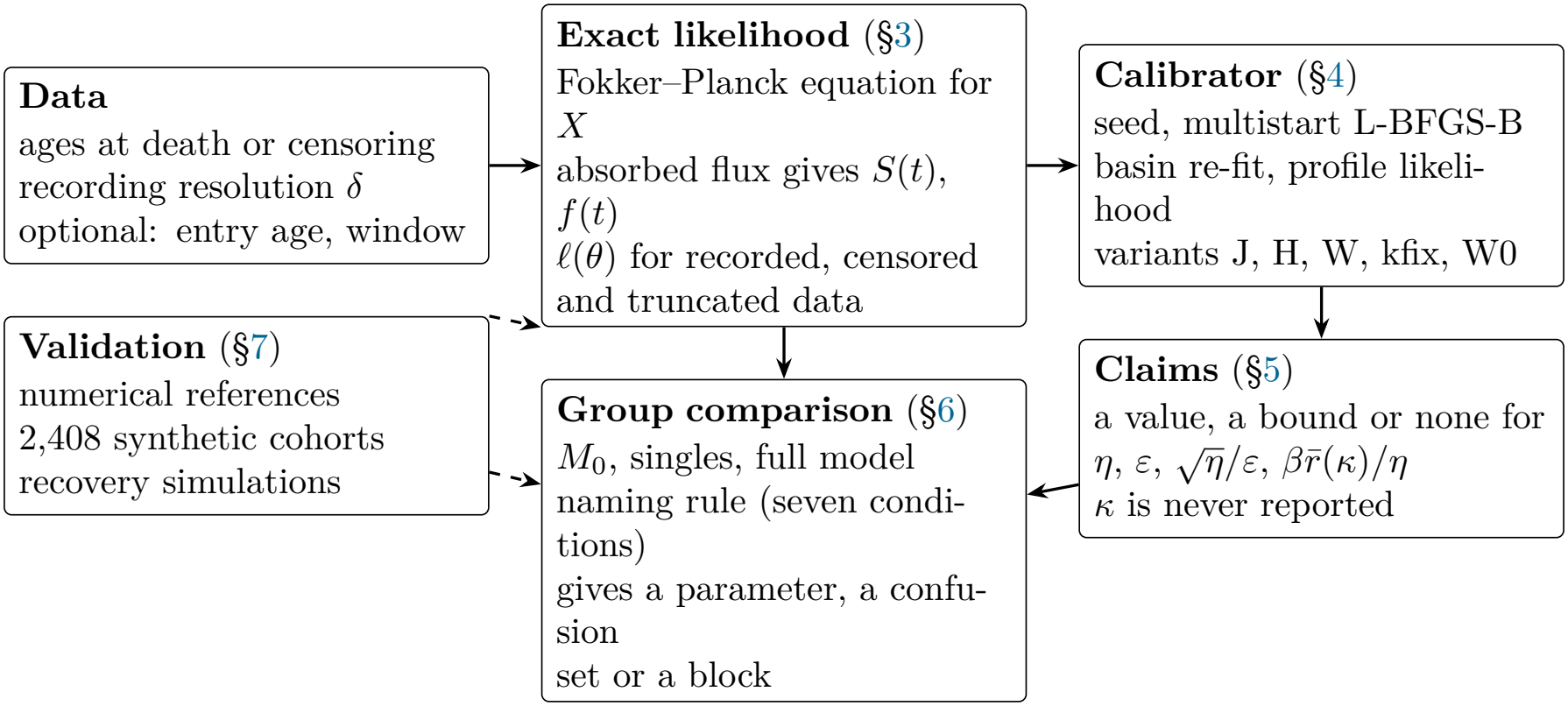
From survival data to claims about SR parameters. A cohort’s ages at death (with censoring, recording resolution and an optional entry age or fit window) enter an exact likelihood computed from the Fokker–Planck equation of the model. The calibrator maximises it and reports, for each identified quantity, a value, a bound or no claim. Two groups are compared by fitting effect models on the same likelihood. Each part is validated against numerical references, a library of synthetic cohorts with known parameters, and recovery simulations (dashed).

### Interventions and group differences

A treatment or a difference between groups is represented as a multiplier *m* on one parameter *p ∈ {η, β, ε, κ, X*_*c*_, *A, h}*, or on time (time rescaling), acting on an age window [*t*_0_, *t*_1_). Before *t*_0_ the treated group shares the reference parameters exactly. *t*_0_ = 0 compares two cohorts over the whole life; *t*_0_ *>* 0 models a late-life intervention. A threshold change at *t*_0_ *>* 0 is implemented by moving the absorbing boundary, not by the rescaling above, because the rescaling is exact only from birth (Section 7.4).

## 3 The likelihood

The likelihood of a cohort is computed from the exact distribution of the first-passage time of the process in eq. (1), not from a simulation or a fitted curve. This section gives the equation that is solved, its discretisation, the observation model that turns survival and absorbed-mass curves into a log-likelihood, and the grid rules that set the numerical resolution.

### The Fokker–Planck problem

Let *p*(*x, t*) be the density of damage among individuals that are still alive at age *t* (with *A* = 1, so *Y* (*t*) = *t*). It obeys the Fokker–Planck equation of eq. (1) [15],

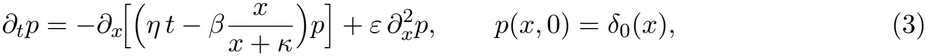

on 0 *< x < X*_*c*_ = 1. The boundary at 0 is reflecting (zero flux) and the boundary at *X*_*c*_ is absorbing, *p*(*X*_*c*_, *t*) = 0. The survival function is 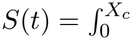*p* d*x*. Individuals die by crossing *X*_*c*_, so the death density is the flux absorbed at the boundary,

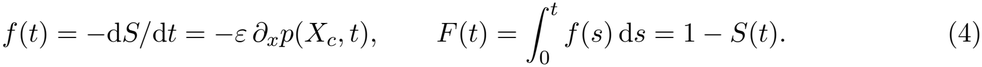

Time enters through *τ* = *t/L*, where *L* is the Kaplan–Meier mean lifetime of the cohort [16]. In *τ* the problem has the rates *ρ*_*η*_ = *L*^2^*η, ρ*_*β*_ = *Lβ, ρ*_*ε*_ = *Lε* and the unchanged *κ*, so that all quantities are of order one. An external hazard *h* (Section 2) acts outside the equation: the observed survival is *S*_*h*_(*t*) = *S*(*t*) *e*^*−ht*^.

### Discretisation

The interval (0, *X*_*c*_) is divided into *N* cells of width Δ*y* = 1*/N* with cell values *p*_*j*_. The flux between cells *j* and *j* +1 uses the Scharfetter–Gummel scheme [17], which stays positive and accurate when drift dominates diffusion:

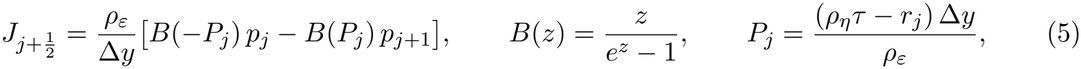

where *r*_*j*_ = *ρ*_*β*_*y*_*j*_*/*(*y*_*j*_ + *κ*) is the removal rate at the cell centre. The flux is zero at the wall at 0, and the flux out of the last cell, 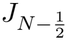, is the absorbed flux of eq. (4). Writing the resulting tridiagonal operator as *A*(*τ*), time is advanced by backward Euler for the first steps, which damps the *δ*-function start, and then by the second-order backward differentiation formula BDF2 [18],

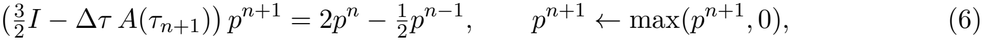

with the corresponding variable-step coefficients on a non-uniform mesh. The first 20 steps are backward Euler. Clipping negative values to zero keeps the density a density; the mass it adds back is accounted for below. The march stops when *S* falls below 10^−11^ and *τ >* 0.3, since later deaths carry no probability, and *S* is made monotone afterwards. The absorbed mass *F* is accumulated step by step from the flux 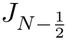 with the same time-stepping weights, plus the mass restored by the clip. The reason is round-off. An early death has mass *F* (*a* + *δ*) *−F* (*a*) that can be many orders of magnitude below one; computed as *S*(*a*) *− S*(*a* + *δ*) it is a difference of two numbers near one and is lost in round-off, whereas every term accumulated into *F* is small and positive and keeps full relative precision. The interval mass is therefore taken from *F* wherever *F* is the smaller operand, and from *S* otherwise; the two are equal in exact arithmetic. Gradients of the log-likelihood with respect to log *θ* are exact, obtained by a hand-written reverse sweep of the march.

### Observation model

A cohort has, for each individual *i*, a recorded age *a*_*i*_, an event flag *d*_*i*_ (1 death, 0 right-censored) and a recording resolution *δ*. A death recorded at *a*_*i*_ is scored on [*a*_*i*_, *a*_*i*_ +*δ*). Under census-based recording, an animal found dead at census *c* was alive at the previous census, so it is entered with *a*_*i*_ = *c − δ*. The contribution of individual *i* is

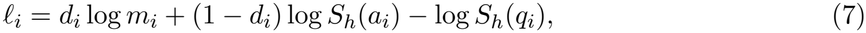

with the interval mass of a death and its external-hazard correction

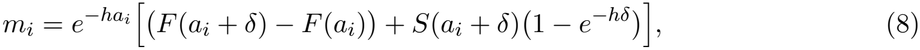

which reduces to *F* (*a*_*i*_ +*δ*) *−F* (*a*_*i*_) when *h* = 0. For exact (continuous) death times *m*_*i*_ is replaced by the density 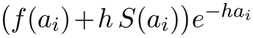. The total is *ℓ*(*θ*) = ∑_*i*_ *ℓ*_*i*_, each term is floored at a log-probability of −700 so that one impossible death does not make the likelihood undefined, and *ℓ* =*−∞* if the sum is not finite. The quantity *q*_*i*_ in eq. (7) is the entry age. It is zero for individuals observed from birth; individuals first observed at age *q*_*i*_ *>* 0 (left truncation, as in the group comparisons of Section 6) are conditioned on survival to *q*_*i*_, which is the last term.

#### Right censoring

A censored individual contributes log *S*_*h*_(*a*_*i*_), the probability of surviving to its last observation.

#### Fit window

[lo, hi). A window restricts the likelihood to the part of life in which the model is trusted. Individuals recorded before lo are dropped, every remaining individual enters with *q*_*i*_ = lo (condition on *S*_*h*_(lo)), and individuals alive or recorded as dying at or after hi, including a death whose recording interval crosses hi, are censored at hi. The window edges are snapped to the recording grid.

#### Ties

Individuals with the same recorded age have the same term; with interval scoring no tie-breaking rule is needed. One tie is not harmless. If all censored individuals share one age *t*_*c*_ equal to the last census, a death recorded in the recording interval that contains *t*_*c*_ may have occurred after *t*_*c*_, while the censored are credited with *S*(*t*_*c*_); scoring that death over its whole interval counts the sliver after *t*_*c*_ twice and biases *η* upward. These deaths are therefore relabelled as censored at their own recorded age (Section 4).

### Parameters that change with age

The engine accepts parameter changes on age segments [*t*_*s*_, *t*_*s*+1_), each with its own multipliers on *η, β, ε, κ, X*_*c*_ and *A*; this is how Section 6 represents a treatment started at age *t*_0_. Parameters are constant within a segment and the density is carried across the edge unchanged. The production term uses the accumulated damage-production units *Y*, which grow at the rate *A* of the current segment (so *Y* is continuous and only its slope changes at an edge), whereas removal, noise and the time step are not rescaled. Segment edges are snapped to the nearest grid node; the step that starts at the edge is a backward Euler restart. A change of the threshold moves the absorbing cell: raising it exposes empty cells, and lowering it absorbs at once the mass above the new threshold, which is added to *F* as a pulse of deaths at the edge. This is exact on the grid; a threshold change is not equivalent to rescaling the other parameters except from birth (Section 2).

### Grid rules

The numerical resolution is set from the data by rules that were calibrated on the benchmark (Section 7.1); all constants are listed in Table S1 of the SI.

- *Scale and horizon. L* is the Kaplan–Meier mean. The horizon is a multiple of the last recorded age and the nominal step divides it into a fixed number of steps (SI Table S1).
- *Recording ceiling*. The step is at most *δ/*(3*L*), so that a recording interval spans at least three steps. Where this would fall below 3 *×* 10^−4^ the ceiling is held at that value and *N* is doubled to 1800.
- *Graded early mesh*. The march starts with steps of 10^−8^ that grow by a factor 1.05 per step up to the nominal step. Deaths in the first recording intervals then keep a small grid error; with a uniform start they can be several nats off.
- *The N rule*. The number of cells is *N* = 900 *·* 2^*k*^ for the smallest *k≥*0 for which the predicted error of the interval-relevant deviances, *E*_900_ *q*^*k*^, is at most 0.2 nats, with a cap of 3600 cells. The error at *N* = 900 is predicted from the cohort size *n* and the Kaplan–Meier coefficient of variation (CV) of the lifetime, log_10_ *E*_900_ = −3.034 + 0.428 log_10_ *n* + (−0.9) log_10_ CV, fitted on 134 cohorts, with the error contracting by *q* = 0.6 per doubling of *N*. The prediction comes from a grid study of 166 stored cohorts, chosen because they were numerically hard (Section 7.1, Figure 4). For each cohort, *E*_900_ is the largest error of the deviance on *N* = 900 cells at the points that set the interval edges, measured against a Richardson limit from grids of up to 14400 cells; the regression uses the 134 cohorts whose values are reproducible, and its residual standard deviation is 0.56 decades. The rule is a median model with no safety margin: the measured error exceeds the prediction for 66 % of these cohorts. The contraction *q* is a chosen value. It is slower than the measured median on non-human cohorts (0.49) but faster than on human cohorts (0.74), so the rule under-refines large human life tables.
- *The step rule for sharp cohorts (`DT_RULE`)*. When lifetimes are tightly clustered, the time error dominates and the step is capped at CV*/*80. The rule applies only where the CV, corrected for the recording resolution, 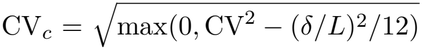, is below 0.05. The correction removes the spread that recording adds: a death known only to lie in an interval of length *δ* is, within it, uniform, and a uniform distribution over an interval of length *δ* has variance *δ*^2^*/*12 (in units of *L*, (*δ/L*)^2^*/*12). Without the rule, BDF2 overshoot and the positivity clip set *S* to zero past the mean and every later death falls on the numerical floor.

Cost is proportional to *N* times the number of steps, so the rules for large cohorts and sharp cohorts increase run time (Section 4, Section 10).

### Heterogeneity

A population with a spread of one parameter (for example the threshold) is a mixture over Gauss–Hermite nodes of that parameter: the survival, absorbed-mass and density curves are averaged over nodes, and the observation terms of eq. (7) are applied once to the mixture, so that conditioning on entry divides the mixture rather than mixing conditional terms. This is available in the engine but is not part of the released calibrators and is not validated for calibration (Section 10).

## 4 Estimation

The calibrator, called J, maximises the likelihood of Section 3 over *θ* = (*η, β, ε, κ*) and reports, for each parameter, a profile-likelihood interval and the claim that the interval supports. Variants add an external hazard and a fit window (H), pin *κ* (kfix), fit a window without a hazard with profile intervals (W), or fit a window without a hazard by an earlier envelope method (W0). All pseudocode is in SI Section S1.

### Seed and maximum likelihood

Individuals are first prepared: the censoring-tie relabelling of Section 3 is applied where its pattern holds, and the grid is chosen. A deterministic least-squares fit to the Kaplan–Meier curve gives a seed. The log-likelihood is then maximised in *z* = log *θ* by bounded L-BFGS-B [19, 20] on exact gradients from two starts, the seed and the seed with *ε* multiplied by 4, and the better optimum is kept. The search box is [10^−12^, 10^3^] for *η, β* and *ε* in the time unit of the data, and [10^−3^, 300] for *κ* (the box in *κ* is in units of the threshold). The upper edge of *κ* is a modelling choice: for *κ ≫* 1 removal is linear in *x* and *β* and *κ* trade off along a ridge, so an upper end of raw *β* may be set by the box and not by the data (Section 5). Stopping tolerances and iteration limits are in SI Table S1.

### Profile walks

For each parameter *p* the profile log-likelihood *ℓ*_*p*_(*v*) = max *ℓ*(*θ*) over the other parameters with *θ*_*p*_ = *v* is evaluated at nodes placed by an adaptive walk outward from 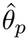 on each side, in log *v*. The first step is 0.05 decades and grows while the deviance 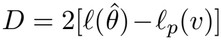 changes slowly, up to 2 decades; a step that makes *D* jump by more than 4 is rejected and retried with the step divided by 3. A side stops at *D ≥* 10, at the search box, or after 24 accepted nodes. Each node is a bounded L-BFGS-B solve over the other three parameters, warm-started from the previous node, and restarted from the seed’s values when it lands in a degenerate corner (for example *β* at its floor, which switches removal off). Three passes follow. *Repair* : a node whose value is lower than a node further out by more than 0.2 nats is re-solved from that node’s solution, because a warm-start chain that stalls once stays stalled. *Polish*: the nodes that place the two interval edges, and the node just inside each, are re-solved from several fresh starts (the optimum’s nuisance values, the seed’s, a neighbour’s, and the opposite corners of *κ*); the edge moves outward if the polished node now falls inside, at most 12 times per side. *Bisection*: a crossing bracket wider than 0.3 decades is bisected, at most 6 times per side, so that an edge is not set by a coarse node. Figure 2A shows one walk on an illustrative profile, with the growing steps, a rejected step and the two ways a side stops; Figure 2B sketches the three passes.

**Figure 2:**
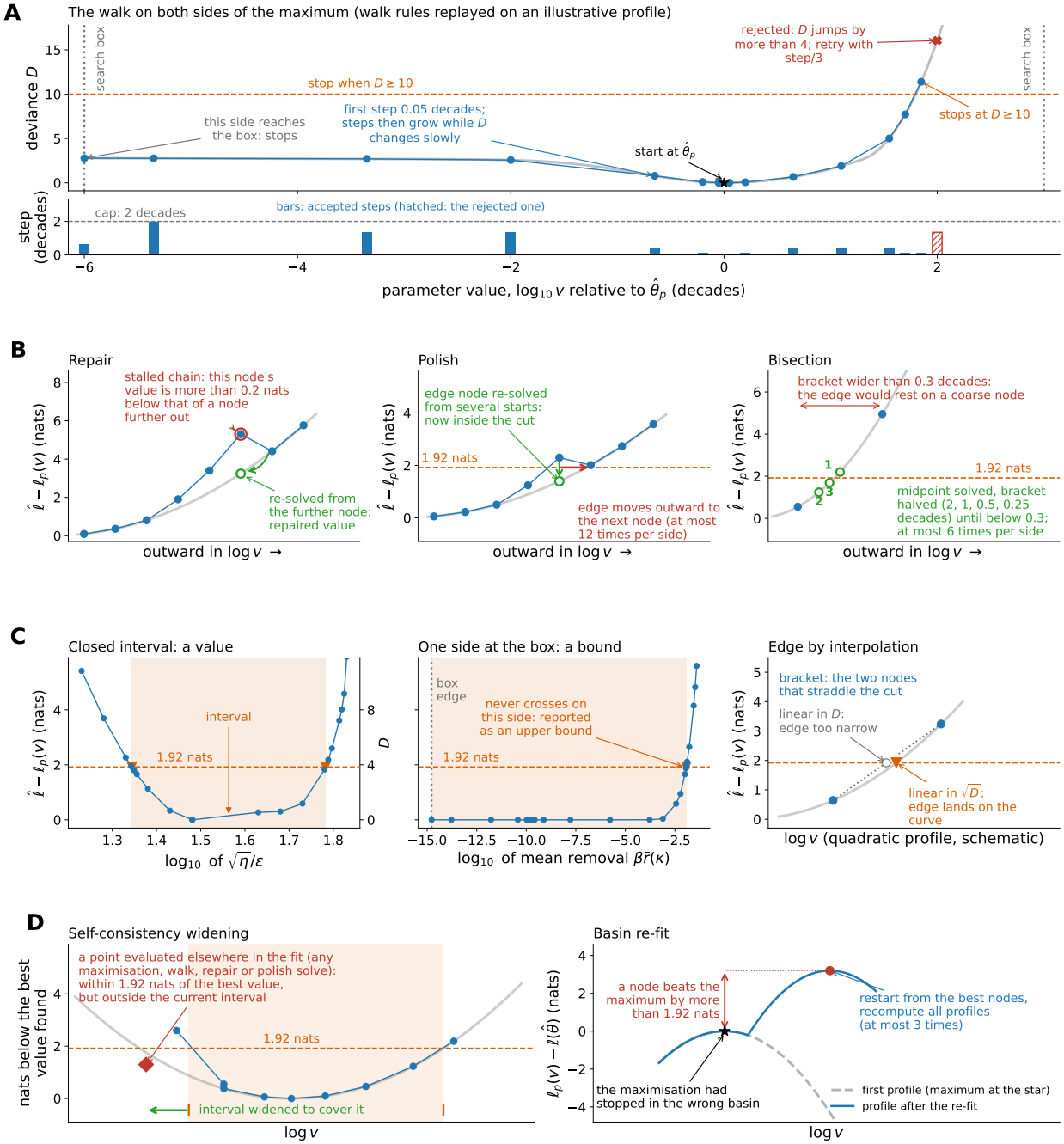
How a profile is walked, repaired and turned into an interval. **A**, the walk on both sides of the maximum 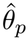, in log_10_ *v*. Blue dots are accepted nodes, the lower strip shows the step taken to each. The first step is 0.05 decades; it grows while *D* changes slowly, up to 2 decades. A step that raises *D* by more than 4 is rejected (red cross, hatched bar) and retried with the step divided by 3. A side stops at *D ≥*10 (right) or at the search box (left). **B**, the three passes that follow, shown as sketches. *Repair* : a node whose value lies more than 0.2 nats below that of a node further out is a stalled warm start; it is re-solved from the further node (green circle). *Polish*: the node that places an edge is re-solved from several starts; it now falls inside the cut, so the edge moves outward (at most 12 times per side). *Bisection*: a bracket wider than 0.3 decades is halved by midpoint solves (numbered), at most 6 times per side. **C**, from nodes to interval. Left: a closed interval, the set of *v* within 1.92 nats of the maximum (shaded; right axis: *D*). Middle: a profile that stays flat to the box on one side crosses the cut on the other only, so J reports a bound, not a value. Right: each edge is placed by interpolating 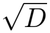 linearly against log *v* between the two nodes that straddle the cut; this is exact for a quadratic profile, whereas interpolating *D* itself would place the edge too close to the maximum. **D**, the two safeguards. Left: a point evaluated anywhere in the fit that lies within 1.92 nats of the best value but outside the interval widens the interval to cover it. Right: a profile node that beats the reported maximum by more than 1.92 nats shows that the maximisation stopped in a wrong basin; the fit restarts from the best nodes, recomputes all profiles, and repeats this at most 3 times. *Real and illustrative parts*. C, left and middle, are stored walks of two benchmark cohorts (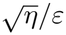 of `ratio-lo/cv-mid/n-`10000; 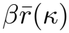 of `ratio-lo/cv-broad/n-`1000), including the nodes added by repair, polish and bisection. In A the step rules are replayed on an invented profile; B, C right and D are sketches.

### Intervals

The interval of *p* is the set of *v* with deviance below the 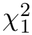 quantile at level 0.95, 3.84, i.e. within 1.92 nats of the profile maximum [21, 22]. Its edges are the first crossings outward from the outermost accepted nodes, interpolated linearly in 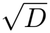 against log *v*, which is exact for a quadratic profile. Two safeguards guard against edges that are too narrow. First, *self-consistency widening*: the interval is extended to cover every point that the fit evaluated anywhere (in the maximisation, the walks, repair, polish) and whose log-likelihood lies within 1.92 nats of the best value found. Second, a *basin re-fit*: if any profile node beats the reported maximum by more than 1.92 nats, the maximisation stopped in a wrong basin, and it is restarted from the best nodes and from a ladder of larger *η*, all profiles are recomputed, and this is repeated at most 3 times. Figure 2C shows the cut, the interpolated edges and a one-sided case on stored walks, and Figure 2D sketches the two safeguards.

### From profile to claim

The shape of each profile decides what J claims. A profile that crosses the cut on both sides gives a *value*: the closed interval. A profile that crosses on one side only gives a *bound*, an upper bound if only the upper end is finite and a lower bound otherwise. A profile that crosses on neither side, or has too few finite nodes, gives *no claim*. Ends are clipped to the search box, and the point reported with a claim is 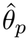. For *κ* most profiles are flat: no claim was made for a fraction 0.74 of the v6 benchmark cohorts. Quantities that survival data do identify but that are not coordinates (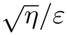, the mean removal 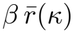) are claimed by profiling the quantity itself with the same walk, constrained to log *g*(*z*) = *c*, rather than by combining the intervals of the parameters.

### Variants

#### H (external hazard and window)

H adds a constant external hazard *h* as a fifth, nuisance coordinate in a box [10^−6^*/L*, 10*/L*] (units of the Kaplan–Meier mean lifetime), and accepts a fit window [lo, hi) as in Section 3. Its extra starts are a Makeham curve fit and a ladder of hazard values; a second chain solves each profile node with *h* reset to its floor, so that H’s profiles cannot fall below those of J on the same data. *h* is never reported: it is not a claimed quantity, it can trade off against removal, and only its effect on the other intervals is of interest. On sharp cohorts with a hazard the likelihood grid can be off by up to 13.6 nats (Section 10).

#### kfix (κ pinned)

Because *κ* is not identified, a variant fixes it at *κ*_0_ and fits (*η, β, ε*) only. The coordinate is masked (the parameter vector and all code paths are unchanged), the seed is mapped to *κ*_0_ keeping *β/*(1 + *κ*), and no profile of *κ* is computed. We recommend *κ*_0_ = 0.001, for which removal is nearly zero-order (saturated) over the whole damage range and 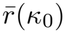 is close to one. kfix claims are conditional on *κ* = *κ*_0_. It claims *η, ε* and the identified 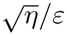 with the usual shapes, and *β* at *κ*_0_, which is not the *β* of the data-generating process unless that process also has *κ* = *κ*_0_. Mean removal is therefore read as 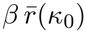, never as *β/*(1 + *κ*). One run costs 0.54 of the total CPU of the *κ*-free fit on the benchmark’s medium tier. An H-kfix combines the two.

#### W (windowed calibrator, h = 0)

W is the calibrator J with a fit window and no external hazard. It is `sraging’s` composition of J 1.0.1 with the window switched on and the hazard switched off; no release of the calibrator itself ran it. It maximises the likelihood of the observations inside the window [lo, hi), conditioned on survival to lo and censored at hi (Section 3), and it uses J’s profile walk, interval widening and claim shapes unchanged. Without a window it returns exactly what J returns: every number of the fit was equal on 3 cohorts. With a window it gives the same fit as the frozen 1.0.1 code run with the same switches (4 pairs of fits, W and H on two windowed cohorts). One effect of the window is common. A death recorded at hi happened after the window closed, so it is censored at hi; over the 260 windowed fits of the benchmark this censored a median of 0.13 % of a cohort’s records and at most 46.7 %. An open window, hi =*∞*, needs a recording interval *δ*: hi is then set to the first grid point past the last record. The window is one per cohort; per-individual entry ages are refused. Use W when the data cover only part of life and there is no reason to add an external hazard: animals enrolled at an age, a life table that starts late, a study stopped before the last deaths. Use H instead when an age-independent external hazard is part of the question. Use W rather than W0, because W has profile intervals with claim shapes and a measured coverage (Section 7.2). On the small and medium cohorts where W and H both gave a closed claim whose upper end the data set, the two were about equally wide: the paired median of log_10_(width of W / width of H) was −0.006 dex for *η* (66 cohorts) and −0.051 dex for *ε* (85).

Read the upper ends of W’s claims with care. On these windows *η, ε* and *β/κ* slide together along a ridge of the model that ends at the search box, so an upper end is often the box’s and not the data’s. Some upper ends were also stopped short by the profile walk and then widened to points the fit had already evaluated. The claim label says which. An upper end labelled *box-limited* or *edge not found* means “at least this”, not the end of the interval. Use the lower ends. Read the ratio *η/ε*, which closed and covered the truth where *η* alone stayed open; 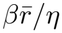 closed less often and was otherwise an upper bound, which also covered the truth (Section 7.2). Apply this at every sample size. For *n ≥* 25,000 rows the software also warns, because the large synthetic cohorts at human life tables showed most upper ends not set by the data; the warning is keyed to sample size, but below that size the same life tables behave the same way, and the labels are then the only signal.

#### W0 (windowed engine fit, h = 0)

W0 is the earlier envelope fit for the same case. It is the maximum-likelihood fit of the model with *h* = 0 on the windowed observations, conditioned on *S*(lo) and censored at hi, with the same grid and likelihood as H. It is an engine fit rather than a calibrator run. The point estimate is the best of several bounded L-BFGS-B fits from different starts (the null fit of a hazard test, a fit of the windowed data by J’s model, and H’s optimum with *h* set to zero), each with one jittered restart; it can be run with *κ* free or pinned. W0 has no profile walk and no claim shapes. Its intervals come from a likelihood envelope: the (*β, κ*) plane is covered by a coarse grid; at each node *η* and *ε* are re-fitted; the direction in (log *η*, log *ε*) along which the likelihood is flattest is walked both ways to a cut slightly beyond the nominal one; and the interval of any quantity is its range over the nodes whose log-likelihood is within 1.92 nats of the global maximum. The range over a finite set of nodes can be narrower than the profile interval where nodes are sparse. W0’s envelope intervals have not been scored against the truth, and W0 is project code, not part of the released package. A study that used W0 should compare it with W on its own data, as in the bridge procedure of SI Section S4.

### What the user supplies and receives

The input is a vector of ages (in any time unit, used consistently, since the box is in that unit), event flags (1 for death, 0 for censored), the recording resolution *δ*, or a statement that times are exact, and for H, W or W0 an optional window [lo, hi). The output is the point estimate 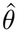, a claim per parameter (shape, ends, point), claims for the identified combinations, the log-likelihood, the grid that was used, and a set of truth-free warnings: a profile that found a better point, a death on the numerical floor, a censoring tie, recording ages that are not on the *δ* grid, an estimate on the upper edge of the box (Section 9).

### Cost

A fit evaluates the likelihood and its gradient thousands of times, since every profile node is itself an optimisation. The cost below is CPU time per complete fit, that is, the maximum-likelihood search and all profile intervals, read from the stored records of the benchmark runs (1,776 cohorts for each of the calibrator J and its external-hazard variant H; a third run of J adds the sharp cohorts). The median fit takes 1,106 CPU-seconds (18 minutes) for J, with a 90th percentile of 4,218 (70 minutes) and a maximum of 19,613 (5.4 hours). H costs about twice as much: median 2,280 (38 minutes), maximum 10.1 hours. Cost rises with *n* because the *N* rule raises the grid: of the J fits, 1,254 used *N* = 900, 270 used 1800 and 252 used 3600 cells, and the median rises from 807 CPU-seconds below 10^3^ individuals to 2,972 above 5 *×*10^4^ (Table 1).

**Table 1:**
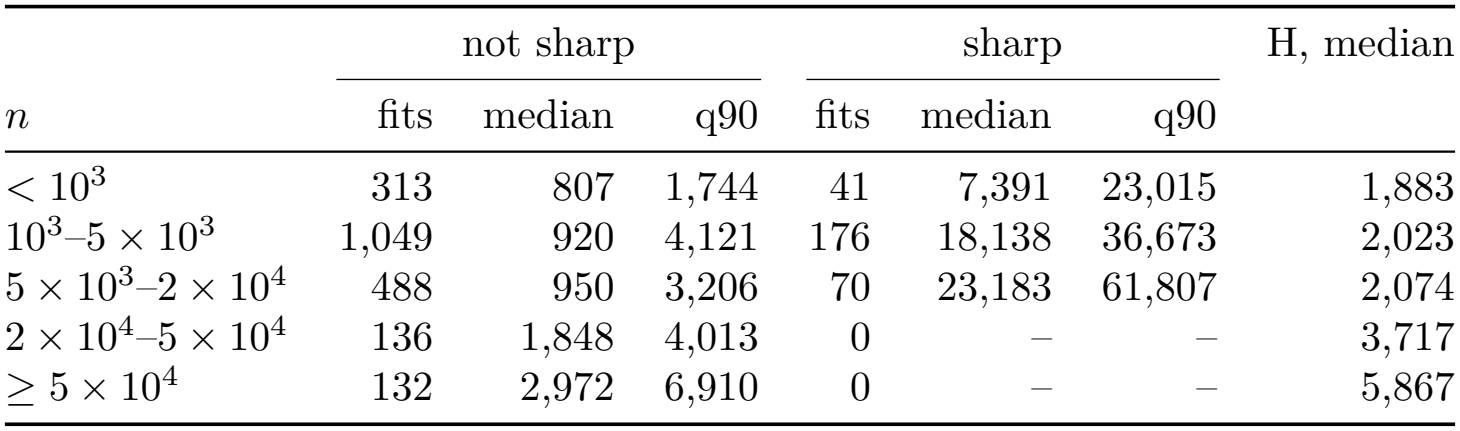
CPU-seconds per complete fit by cohort size and sharpness (calibrator J, run with the sharp cohorts included), and the median for the external-hazard variant H on the main cohort set. “Sharp” means the step rule applies (CV_*c*_ *<* 0.05). Counts are fits; q90 is the 90th percentile. No sharp cohort has *n ≥* 2 *×* 10^4^.

|  | not sharp |  |  | sharp |  |  | H, median |
| *n* | fits | median | q90 | fits | median | q90 |  |
|---|---|---|---|---|---|---|---|
| < 10<sup>3</sup> | 313 | 807 | 1,744 | 41 | 7,391 | 23,015 | 1,883 |
| 10<sup>3</sup>–5 × 10<sup>3</sup> | 1,049 | 920 | 4,121 | 176 | 18,138 | 36,673 | 2,023 |
| 5 × 10<sup>3</sup>–2 × 10<sup>4</sup> | 488 | 950 | 3,206 | 70 | 23,183 | 61,807 | 2,074 |
| 2 × 10<sup>4</sup>–5 × 10<sup>4</sup> | 136 | 1,848 | 4,013 | 0 | – | – | 3,717 |
| ≥ 5 × 10<sup>4</sup> | 132 | 2,972 | 6,910 | 0 | – | – | 5,867 |

Sharp cohorts are the expensive case. Where the step rule applies (CV_*c*_ *<* 0.05), the median fit takes 18,322 CPU-seconds (5.1 hours; 90th percentile 12.3 hours, maximum 32.0), against 1,001 (17 minutes) for the other 2,118 fits of the same run, a factor of 18. The factor holds at matched *n*: for 10^3^ *≤ n <* 5 *×* 10^3^ the medians are 18,138 and 920 CPU-seconds. A user with a sharp cohort should therefore expect hours, not minutes. Counted as CPU per likelihood or gradient evaluation (the whole fit’s CPU divided by the number of evaluations, so including start-up and the profile search), the J median is 110 ms at *N* = 900, 165 ms at *N* = 1800 and 285 ms at *N* = 3600. The records hold no timing of a single evaluation (the stored MLE time covers only the first stage while the evaluation count covers the whole fit), so these are averages.

These are CPU seconds, not wall-clock time, and they were measured on a mixed cluster: 5 CPU models (Intel Xeon Gold 5320, 6230R and 6438Y+; AMD EPYC 9754 and 9634). Within J the median is 828 CPU-seconds on EPYC 9754 and 1308 on Xeon Gold 5320, so absolute times can differ by tens of percent with the host. The sharp-cohort run did not control for host, and its cohorts overlap those of the main run.

## 5 What survival data identify

A survival curve is the distribution of one number per individual, the first-passage time of *X* to the threshold. Not every parameter of Eq. (1) can be recovered from it. This section states which combinations can, which cannot, and the rules for reporting them that follow; Section 7.3 gives the evidence. Table 2 lists every quantity a user might report, says whether survival data pin it and how to report it, and gives the coverage and error that the released calibrator achieved on the benchmark.

**Table 2:** What survival data identify, how to report it, and how well the calibrator recovers it. *Identified?*: whether the survival curve constrains the quantity (pinned), leaves it free along the ridge of Eq. (9) (not pinned), or the quantity is removed by the choice *X*_*c*_ = 1 (fixed by convention). *Report*: what the reporting rules of this section allow: a value (closed 95 % interval), a bound (one-sided interval, no confidence level), or no claim. The remaining columns are measured on the pure arm of the reference run of Section 7.2: calibrator J, version 1.0.1, library v6, 688 simulated cohorts whose truth is known. *Closed claims*: share of cohorts for which the calibrator reported a closed interval. *Coverage*: among those closed intervals, how many contained the true value (nominal 0.95). *Median error [IQR]*: median and interquartile range, over cohorts, of the absolute error of the point estimate in decades, |log_10_(estimate*/*truth) |. *Median width*: median width of the closed intervals, in decades. Dashes: the column does not apply. ^*a*^ Version 1.0.1 stores point estimates for these combinations but no interval, so closed share, coverage and width were not measured for it (Section 10); the error column is measured. ^*b*^ *η/ε* is the square of 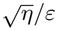, so its error in decades is twice as large. ^*c*^ Not the v6 reference run: calibrator J 1.0.1 run together with a twin that also reports intervals for the combinations, on the 94 cohorts of the medium tier of the previous library (v5) used in the *κ*_0_ study (pure, censored and real-data-derived arms). For 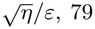 of 94 closed intervals covered the truth; for 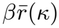, 47 of 50. On the same cohorts *η*’s closed coverage was 0.839, so the shortfall from 0.95 is a property of these harder cohorts, not of the combination. ^*d*^ Evaluated at the fitted maximum-likelihood point, with *κ* taken from the fit even where it is declined; the record flags these cohorts. For *κ* itself the error is over the 56 cohorts where a bound gives a point, and for *β* over the 685 cohorts with a point.

| Quantity | Identified? | Report | Closed claims | Coverage (hits/closed) | Median error [IQR] | Median width |
|---|---|---|---|---|---|---|
| *η* | pinned | value | 93.6 % (644/688) | 0.958 (617/644) | 0.05 [0.02, 0.17] | 0.45 |
| *ε* | pinned | value | 95.1 % (654/688) | 0.959 (627/654) | 0.05 [0.02, 0.16] | 0.46 |
| √*η*/*ε* | pinned | value | no interval stored<sup>*a*</sup> | 0.84 (79/94)<sup>*c*</sup> | 0.03 [0.01, 0.10] | not measured<sup>*a*</sup> |
| *η*/*ε*<sup>*b*</sup> | pinned | value | no interval stored<sup>*a*</sup> | not measured<sup>*a*</sup> | 0.02 [0.01, 0.04] | not measured<sup>*a*</sup> |
| *β* *r̄*(*κ*) | pinned | value or bound | no interval stored<sup>*a*</sup> | 0.94 (47/50)<sup>*c*</sup> | 0.18 [0.05, 0.47]<sup>*d*</sup> | not measured<sup>*a*</sup> |
| *β* *r̄*(*κ*)/*η* | pinned | value or bound | no interval stored<sup>*a*</sup> | not measured<sup>*a*</sup> | 0.07 [0.02, 0.25]<sup>*d*</sup> | not measured<sup>*a*</sup> |
| *β* | not pinned | bound | 40.8 % (281/688) | 0.968 (272/281) | 0.29 [0.09, 0.77] (*n* = 685) | 3.29 |
| *κ* | not pinned | no claim | 0.0 % (0/688) | – | 1.02 [0.62, 1.24] (*n* = 56) | – |
| *β*/(1 + *κ*) | not pinned | no claim | no interval stored<sup>*a*</sup> | not measured<sup>*a*</sup> | 0.21 [0.06, 0.50]<sup>*d*</sup> | not measured<sup>*a*</sup> |
| *X*<sub>*c*</sub> | fixed by convention | none (*X*<sub>*c*</sub> = 1) | – | – | – | – |

### The threshold cancels

The rescaling *X → X/X*_*c*_ of Section 2 leaves the first-passage distribution unchanged, so *X*_*c*_ is not a parameter of the survival problem. It is fixed at *X*_*c*_ = 1 at no cost, and every damage-valued parameter (*β, κ*, and through *ε* the noise) is read in units of the threshold. After this reduction four parameters remain, and they are still not all identified.

### What a survival curve pins

Production (*η*) and noise (*ε*) are identified, as is the time-scale-free combination 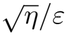 (it is unchanged by time rescaling, (*η, ε*) *→* (*a*^2^*η, aε*)). Removal enters only through the saturating term *X/*(*X* + *κ*), and a survival curve constrains the removal rate *averaged over the damage range that trajectories traverse*, 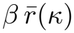 of Eq. (2) [2], not its value at any one damage level. This mean removal is a closed interval for 11 of 19 valid cohorts of the calibration panel and 83 of 151 of the medium tier, where the closed intervals are about 0.65 to 0.75 decades wide; on the others it is an upper bound, which is still an answer (a “removal at most this large”). What the curve does not pin is *κ*, the removal at the threshold *β/*(1 + *κ*) (equivalently the time *β/*(*η*(1 + *κ*)) at which removal at the threshold balances production), and *X*_*c*_. In particular it does not show whether removal saturates (*κ ≲* 1) or is nearly linear (*κ ≫* 1); the evidence is at the moderate cohort sizes of the calibration panel, and whether much larger cohorts can see saturation has not been tested.

### The ridge

The profile likelihood is nearly flat along the curve

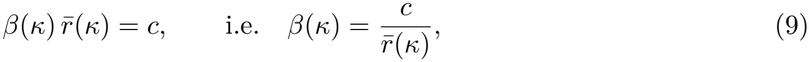

on which *η, ε* and the mean removal *c* are fixed while *κ* moves. Because 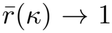 for *κ* → 0 and 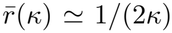 for *κ ≫* 1, raw *β* moves by a factor of about 2*κ* along the ridge, and the removal at the threshold, 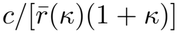, by a factor that approaches 2 (0.30 decades). Across the pinned values of *κ* from 10^−3^ to 300, the log-likelihood of every valid panel cohort but one stayed within the one-parameter 95 % threshold of 1.92 nats of its best value (18 of 19; the exception, a stale optimiser stop, is discussed in Section 7.3), and the median drift across these slices was 0.003 decades for *η*, 0.032 for 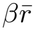, 0.295 for *β/*(1 + *κ*) and 2.77 for raw *β*.

### Pinning *κ* is nearly lossless if removal is read as 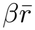

Fixing *κ* = *κ*_0_ with *κ*_0_ = 10^−3^ gives 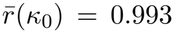, so the fitted *β* is in effect the mean removal. On 94 cohorts of an earlier benchmark library (v5), this variant (kfix) lost calibration on a net of at most 2 of them for any identified quantity, used 0.54 of the CPU time of the free fit, and reports *β* as “*β* at *κ*_0_” and never *κ* (Section 7.3). Pinning is biased when removal is read at the threshold, because that quantity moves along the ridge, in the direction of the pinned *κ*_0_.

### Reporting rules

These follow from the above and apply to every calibrator variant.

1. Report *η* and *ε* as values (closed intervals), and as bounds where an end is open; 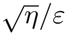 likewise.
2. Report removal as the mean removal 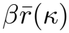 or the ratio 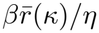, as a value or a bound according to its interval. Raw *β* is a bound, or “*β* at *κ*_0_” under a pinned variant.
3. Never report *κ* or the removal at the threshold *β/*(1 + *κ*). The calibrator declines *κ* on 74 % of the 1,776 reference cohorts (Section 7.3).
4. One-sided bounds are not 95 % bounds. Pooled over the reference cohorts of all arms, the one-sided bounds on *κ* and on *β* covered the truth in 53 % and 71 % of cases (Section 7.2); state them as “at least” or “at most” and give no confidence level.
5. The derived ballistic score 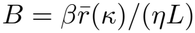 of Section 2 is a function of *η* and the mean removal. It is as well determined as 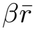 and no better: where 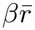 is only an upper bound, so is *B*, and it is never quoted with more precision than the interval of 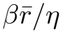.

## 6 Comparing groups: which parameter changed

Most applications ask not for one cohort’s parameters but for what differs between two groups: a treated arm and its control, two strains, the two sexes. This section gives the general procedure; Section 7.4 gives the evidence for its error rates. Studies that cite it should state their own design numbers (groups, housing units such as cages, vials or plates, onset age) and any deviation.

### Effect models

A reference group *R* and a test group *T* share *θ* before the onset age *t*_0_. From *t*_0_ on, the test group differs by a multiplier *m* on one parameter (Section 2). We compare

- *M*_0_, no difference;
- the *singles M*_*p*_, one multiplier on *p ∈ {η, β, ε, X*_*c*_, *A}* or on time (time rescaling), and where relevant *κ* or an added external hazard;
- *M*_full_, the unconstrained model: from *t*_0_ on, each group has its own (*η, β, ε*) (with *κ* at its fixed value, and its own *h* where the reference fit has an external hazard). For *t*_0_ = 0 this is two independent fits. Every single is a special case of *M*_full_, so *M*_full_ is the yardstick for asking whether one multiplier describes the difference adequately (condition 3 below). With *κ* fixed and no external hazard it has two more free parameters than a single.

Pairs of multipliers (*M*_*pq*_) can also be fitted. Whether a pair is identifiable depends strongly on the design (Section 7.4). With arms that each have their own effect size, two-parameter truths were named in only 0.07–0.16 of replicates from one to eight arms. With eight arms spread over four dosing ages and one effect size shared by all arms, some pairs became identifiable, but production against removal (*η* + *β*) never did. A pair is therefore reported only when simulations at the study’s own design show that it can be named (condition 6). For *t*_0_ *>* 0 the likelihood of each individual alive at *t*_0_ is conditioned on survival to *t*_0_ (left truncation at the switch), and the test group’s parameters change on an engine segment that starts at *t*_0_ (Section 3). Each model is maximised in log space with L-BFGS-B on exact gradients [19], from several starts; the value at the returned point is recomputed rather than taken from the optimiser.

### The reference parameters

One direction in log(*η, β, ε*) is not pinned by survival data (Section 5), and an effect estimate can depend on where along it the reference sits. Three treatments are in use, and a result is reported only if it survives the one chosen:

1. *Joint refit: θ* is refitted jointly with *m* for every model, so the comparison is between maximised likelihoods of both groups together.
2. *Pinned ends:* the analysis is repeated with *θ* at the two 95 % ends of the reference’s unidentified profile; a label must survive both ends.
3. *Integration:* the effect is computed along a grid of positions on the unidentified direction and averaged, with the identified directions integrated by a Laplace approximation; the result then depends on the weighting, which must be stated.

### Effect sizes

The multiplier of a single is reported with its profile-likelihood interval: the set of *m* whose profile log-likelihood (all other parameters re-maximised) lies within 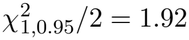 nats of the maximum [21]. The profile is walked outward in log *m* with doubling steps, the crossing is bisected, and the interval is widened to every evaluated point inside the cut. An interval that reaches the search box is reported as a one-sided bound.

### Testing and naming

For a single *p* we write Λ_*p*_ = 2[*ℓ*(*M*_*p*_) *−ℓ*(*M*_0_)]. A parameter is *named* as the one that changed only if every condition below holds:

1. a difference exists: a model-free test on survival (log-rank, or a permutation test over housing units when individuals are clustered) rejects no difference;
2. *M*_*p*_ beats *M*_0_ at a threshold corrected for choosing the best of *K* singles (Šidák [23], then Benjamini–Hochberg across the contrasts reported together [24]);
3. *M*_*p*_ is not rejected against *M*_full_ (likelihood-ratio test with degrees of freedom equal to the difference in free parameters, at level 0.05);
4. *M*_*p*_ is clear of the runner-up single by a fixed margin (2 nats in the studies below);
5. the label is stable: it holds under the alternative reference treatments above, under the alternative fits of the reference (with and without a fit window or external hazard), and when each housing unit is left out in turn;
6. the design can identify it: in simulations at the study’s design, data generated by a change of *p* are labelled *p* in at least 80 % of replicates (recall), and a *p* label is correct in at least 80 % (precision);
7. the model fits each group, not only both together. For each group *g* the *cost* of the joint fit is *c*_*g*_ = *ℓ*_*g*_(own) *−ℓ*_*g*_(joint): the log-likelihood that group loses at the joint fit’s parameters, against the same group fitted alone over the parameters the joint fit moves (divided by the design effect when individuals are clustered). A poor fit to either group, the reference or the treated one, makes it a poor model, so *M*_*p*_ fails if either cost exceeds its bar. The bar is the 95th percentile of the cost when *M*_*p*_ is true, simulated at the study’s design and the fitted effect size; where that simulation has not been run, a model fails if 2*c*_*g*_ exceeds the 99th percentile of *χ*^2^ with as many degrees of freedom as the joint fit moves.

Condition 3 tests the two costs together: with the same free parameters, 2[*ℓ*(*M*_full_) *− ℓ*(*M*_*p*_)] = 2(*c*_*R*_ + *c*_*T*_). Condition 7 tests them one group at a time, so a model that fits the treated group well by distorting the reference, or the reverse, cannot pass on the strength of the other group. Every model’s two costs are reported beside its likelihood, and a figure of a joint fit shows, for each group, the curve of its own fit and that of the joint fit. When condition 6 cannot be met, results are reported at the level the design supports. The first fallback is a *confusion set*: the singles that the design cannot tell apart from the best one. The second is a *group*. The parameters fall into three groups of interest by the process they describe: *production {η, A}, removal {β, κ}*, and *noise and threshold {ε, X*_*c*_ *}*; an added external hazard *h* belongs to none. Confusions are mostly within a group (*η* with *A, β* with *κ*), so a group can often be named when the parameter cannot (Section 7.4). For a pair, the question becomes which groups changed. Coarser partitions (for example production against everything else) can be used; a study states the partition it uses and applies condition 6 to it, with recall and precision computed for groups instead of parameters. An analytic version of condition 6 avoids most simulations: for each true single at the observed effect size, the expected value *D*_*pq*_ of 2[*ℓ*(*M*_*p*_) *− ℓ*(*M*_*q*_)] under *M*_*p*_ is computed exactly from the model’s predicted death distribution. *D <* 1 means the two labels are confusable, and *D ≥* 9 means they separate (validated against recovery simulations, Section 7.4).

### Clustered individuals

Individuals kept together share conditions: mice in a cage, flies in a vial, mosquitoes in a cage, worms on a plate. These housing units, not the individuals, are then the independent units, and likelihood-ratio statistics computed as if individuals were independent overstate the evidence. Below we write *cage* for any such unit. Two corrections are in use:

1. *Whole-cage permutation*. Group labels are permuted among cages (or swapped within cage, for two sexes housed together), and the observed statistic is compared with its permutation distribution. This is valid under exchangeability of cages, at the price of coarse *p*-values when there are few cages; when cages differ in size, the permutations can be restricted to relabellings with similar group sizes, which makes the test conservative.
2. *Design-effect scaling*. The statistic is divided by a factor *c* estimated from the between-cage variance (a cluster sandwich, or a Pearson dispersion *ϕ*), and the interval cut becomes 1.92 *c*. When there are few cages *c* is poorly determined, so it is estimated only from cohorts with many cages and pooled.

Scaling by *c* is approximate. In the one design where it was calibrated by simulation it rejected a true null in a fraction 0.164 of replicates at a nominal 0.05 (Section 7.4). We therefore recommend that the threshold in condition 2 be calibrated by simulating the null at the study’s design (cages, group sizes, measured between-cage variance), and that design-effect scaling be used only where that simulation has been done.

This calibration has not yet been run for designs with few housing units (cages, vials, plates) per group; it is planned as an update (Section 10).

### One animal driving the fit

Before the parameters of any group are interpreted, each cohort fit is checked for leverage: the individual with the largest first-order influence on the reported quantities 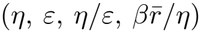 is dropped and the cohort refitted, and the cohort is flagged if any of these quantities moves by more than 1.5*× and* the refit gains more than 1.92 nats. A flagged cohort keeps its data and its fit; its statements carry a caveat. Evidence for the check’s error rates is in Section 7.5.

### Comparing across cohorts

Log-likelihood differences grow with the number of individuals. Whenever two cohorts of different size are compared, or a numerical agreement is judged negligible, the difference is quoted per individual (Δ*ℓ/n*); decision thresholds within one comparison remain absolute.

## 7 Validation

### 7.1 Numerical accuracy

The likelihood of Section 3 is a deterministic numerical solution, so its accuracy can be measured against references that do not share its code. All results below are from stored acceptance runs of the current engine unless marked as the previous solver. Table 3 lists them; the paragraphs give the sub-quantities, including those that failed.

**Table 3:** Numerical checks of the current engine. Each row asks one question about the likelihood; the reference is computed independently of the engine’s code. “Status” is the verdict written to the stored result file: a file is marked “fail” when any of its sub-checks fails, even if the main result passes. The failures are listed in the last column and discussed in the text.

| What is checked | Reference | Main result | Status and failures |
|---|---|---|---|
| *Same numbers as an independent implementation?* The log-likelihood, each of its terms, survival and gradient, compared one evaluation at a time. | a separate NumPy implementation of the same equations, 480 evaluations | worst total error 1.6 × 10<sup>−6</sup> nats (all cohorts but the largest) | fail: 6 evaluations (round-off on the largest cohort; a finite-difference gradient check) |
| *Unlikely deaths scored accurately?* Deaths that the model makes very improbable decide whether a likelihood can be used far from the optimum; their probabilities are tiny differences that lose digits easily. | the same scheme in 60-digit arithmetic, 108 evaluations | worst error 7.4 × 10<sup>−6</sup> nats summed over an evaluation’s unlikely deaths | fail: 5 of 17 evaluations on the largest cohorts (float64 round-off) |
| *Early deaths scored accurately?* Early in life the death density changes fastest, so these terms carry the largest grid error. | a reference converged on successively refined graded meshes | 1313 of 1322 references converged | fail: 9 references did not converge |
| *Converges to an exact answer?* With no production and no removal the survival curve is known in closed form. | closed-form series | observed order 0.999 in the grid spacing, as expected | pass |
| *Unbiased at the truth?* At the true parameters the average gradient of the log-likelihood over many simulated cohorts must be zero. | cohorts simulated from the model | largest \|*z*\| over all features 2.76 (with an external hazard), below the threshold 3.51 | fail: the window and heterogeneity tests could not detect their own planted errors, so they are not informative |

#### Independent implementation

The engine’s log-likelihood terms, survival values *S* and gradients were compared with the frozen NumPy implementation of the original code on 480 evaluations (library cohorts, entry, heterogeneity with a window, and piecewise-constant segments; two time-stepping schemes, parameters at the truth and perturbed). The acceptance limits were 10^−5^ nats for the total, 10^−8^ for each resolved term, 10^−8^ for |Δ*S*|, and a relative 10^−6^ for the gradient against automatic differentiation of a fixed-length march. 474 of 480 evaluations passed. Totals agreed to 6.4 *×* 10^−10^ nats for heterogeneity with a window and to 1.6 *×* 10^−6^ nats on every evaluation other than those on the largest cohort; on library cohorts, resolved terms to 2.0 *×* 10^−10^ nats, |Δ*S*| to 4.7 *×* 10^−10^, and the gradient to 9.2 *×*10^−7^ on all uniform-mesh evaluations. The 6 failures are of two kinds. Of these, 4 are on the largest cohort (a very large and stiff human life table with *n* = 93,893), where the total differs by up to 1.0 *×* 10^−4^ nats, above the required 10^−5^ nats, from float64 round-off in the implicit step. The other 2 are failures of a finite-difference cross-check of the gradient, not of a value: the totals agree to better than 10^−11^ nats there.

#### High-precision reference and the absorbed-flux form

The same discrete scheme was evaluated in mpmath at 60 digits on 108 evaluations whose rows have low probability, the rows that decide whether a likelihood is usable. The reason for including them is a change of formula. The probability mass of a death within a recording interval is the decrease of survival over the interval, a difference of two numbers close to 1 when the mass is small; computed that way (the earlier form) it underflows or is round-off. The engine instead computes it as the increase of the absorbed flux *F* through the threshold, whose operands are small, and uses the survival difference only where its operands are the smaller (Section 3). Against mpmath the absorbed-flux form is within 7.4 *×* 10^−6^ nats summed over any evaluation’s low-probability rows, whereas the earlier subtraction was off by up to 209 nats (Figure 3A). On a panel of 17 evaluations at stored, fitted, seed and perturbed parameters of large cohorts, the error of the earlier form reached 3896 nats at a seed point and 6.3 *×*10^7^ nats at ten times the fitted *η*; at the stored estimate of the *n* = 100,000 cohort the total log-likelihood differed from mpmath by −4.8 *×* 10^−8^ nats for the absorbed-flux form and by 83.25 nats for the earlier one (Figure 3B). The panel has 5 failures of the 10^−5^ nats limit, all from float64 conditioning of the largest cohorts. At three stiff human truths both forms are 9.1 *×* 10^−5^ to 3.0 *×* 10^−4^ nats off; on the *n* = 93,893 cohort the absorbed-flux form is 2.4 *×* 10^−5^ nats off at 1.5 *× ε* and its spread under *±*3-ulp perturbations of the parameters is 1.7 *×* 10^−5^ nats at 1.5 *× η*.

**Figure 3:**
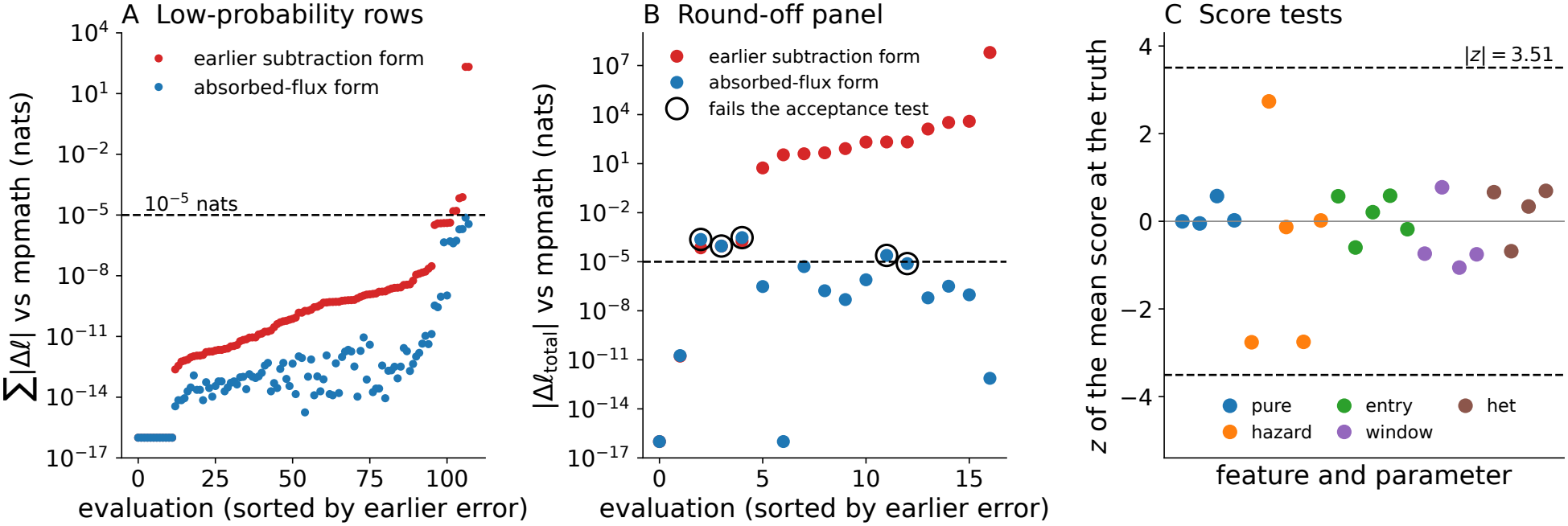
Numerical accuracy of the current engine against mpmath and simulation. **A**, error of the summed log-probability of the low-probability rows of 108 evaluations, earlier subtraction form and absorbed-flux form, sorted by the earlier error (values below 10^−16^ are drawn at that floor). **B**, total log-likelihood error of both forms on the round-off panel, sorted by the earlier error; circles mark the 5 evaluations that fail the 10^−5^ nats limit. **C**, *z* of the mean score at the true parameters over simulated cohorts, for each feature and parameter; dashed lines are the multiplicity-corrected threshold *±*3.51.

#### Analytic anchor

For pure diffusion (*η* = *β* = 0) the survival function has a closed-form series. The scheme reproduces it at observed order 0.999 in the grid spacing (the reflecting wall sits half a cell from the start, so first-order convergence is expected), the maximum |Δ*S*| falling from 3.1 *×* 10^−3^ to 3.9 *×* 10^−4^ when the grid is refined by a factor of eight, and the errors of early-death terms fall monotonically.

#### Score tests against simulated cohorts

At the true parameters the expected score of the exact likelihood is zero. We simulated 200 cohorts of *n* = 2,000 from the SR model with the original Euler/Brownian-bridge simulator (at one eighth of its default time step, because at the default the pure control was biased by several standard errors), computed the likelihood gradient on each, and tested the mean at a multiplicity-corrected threshold of |*z*| = 3.51. The largest |*z*| was 0.58 for the pure control, 2.76 with an external hazard (200 cohorts), 0.60 with left truncation (40 cohorts), 1.06 for a fit window (40 cohorts) and 0.69 for heterogeneity in the threshold (200 cohorts) (Figure 3C). The scoring file as a whole is marked “fail”: the window test with 400 cohorts and the heterogeneity test did not detect their own planted alternatives (a deliberately wrong closing rule for the window; node-by-node conditioning for heterogeneity), so their agreement is not informative at those sample sizes. The window test at 40 cohorts, which did detect its planted alternative (up to |*z*| = 11.1), passed, and the entry test detected its own. We therefore have an informative agreement for the pure, hazard, entry and window features and not for heterogeneity.

#### Early deaths

Early deaths are the most sensitive terms: of 1322 early-death terms, 1313 had a converged graded reference. The remaining 9 (eight in the *n* = 100,000 human cohort, one in a cohort with an added age-0 death) did not converge; on the former the engine’s residuals sum to 190 nats, the largest single term being 134 nats. Grid error is thus a property of the deaths that carry little probability at the fitted parameters; the software lists them in its fit diagnostics rather than correcting them.

#### Previous solver: Fokker–Planck against Langevin simulation (historical)

Before the current engine, an earlier Fokker–Planck solver was compared with the Langevin simulation of the original code on all 35 calibrated preset organisms, with 15,000 simulated individuals each. The Kolmogorov–Smirnov distance between the two survival curves was below 0.05 for 31 of 35 presets, with a median of 0.013. The worst preset had a distance of 0.62; the disagreements were on stiff strong-removal presets, and refining the Langevin time step moved its median lifespan onto the Fokker–Planck value, so they are attributed to the simulator’s step. This is evidence for the previous solver only.

#### Convergence with grid size and time step

The grid-rule study measured how the error of the deviance depends on *N* and on the time step; every number below is from its stored values. It covers 166 cohorts of the calibration benchmark: 68 human cohorts (library life tables with *n* up to 10^5^, among them every human cohort on which an earlier interval check failed) and 98 non-human or synthetic cohorts with *n* from 400 to about 2.5 *×* 10^4^. The log-likelihood was evaluated at the points that decide the intervals (the maximum, the best profile node, and for each parameter and side the two nodes that bracket the 1.92-nat crossing, or the outermost node of an unbounded side) on grids of *N* = 900, 1800, …, 14400 cells at the production step, and at half that step for *N* = 7200. The error *E*_*N*_ of a cohort is the largest |*D*_*N*_ *− D*_ref_| over its edge points with |*D*_ref_ | *≤* 6 nats. The reference *D*_ref_ is a Richardson limit from the three finest grids: with *d* the last increment of the deviance and *r* the ratio of the last two increments, *D*_ref_ = *D*_14400_ + *d r/*(1 *− r*), accepted only if 0 *< r <* 0.9; otherwise the finest value is used and the point is flagged. A second, smaller study crossed *N* up to 28800 with the step divided by 1, 2, 4, 8 on 12 cohorts (6 human and 5 sharp synthetic ones, besides one excluded), with the limit taken at one eighth of the step.

These cohorts are not a random sample. They were chosen because they were hard: large human cohorts and cohorts where the benchmark fits had failed or whose intervals were in doubt. The error model was fitted on the 134 of them in the regime where the numerical value is reproducible (round-off of the log-likelihood at *N* = 7200 below 0.01 nats at the maximum and 0.05 at the best node; 138 of the 166 cohorts). The 40 human and 94 non-human cohorts have *n* from 400 to 100000 and CV from 0.020 to 0.71. The remaining human cohorts have a maximum at the edge of the parameter box, where refining the grid makes the value noisier, not better; they are not part of the fit, and neither are three sharp synthetic cohorts whose maximum is far from the truth. Shares of cohorts within a tolerance below therefore describe this difficult set and understate what a typical dataset would reach.

The error falls by about half with each doubling of *N* (Figure 4A): the median ratio *E*_2*N*_ */E*_*N*_ is 0.50, with a third quartile of 0.65 and a ninth decile of 0.79 (pooled over the doublings from 900 to 7200 at which *E*_*N*_ *>* 0.05 nats; 315 ratios). The contraction is first order, as for the analytic anchor above, on non-human cohorts (median 0.49, ninth decile 0.50) but slower on human cohorts (median 0.74, ninth decile 0.87). The error also depends on the cohort. At *N* = 900 the median is 0.71 nats on human and 0.24 nats on non-human cohorts. For the 23 human cohorts with *n* = 10^5^ the median error is 1.19 nats at *N* = 900, 0.63 at *N* = 3,600 and 0.21 at *N* = 14400.

**Figure 4:**
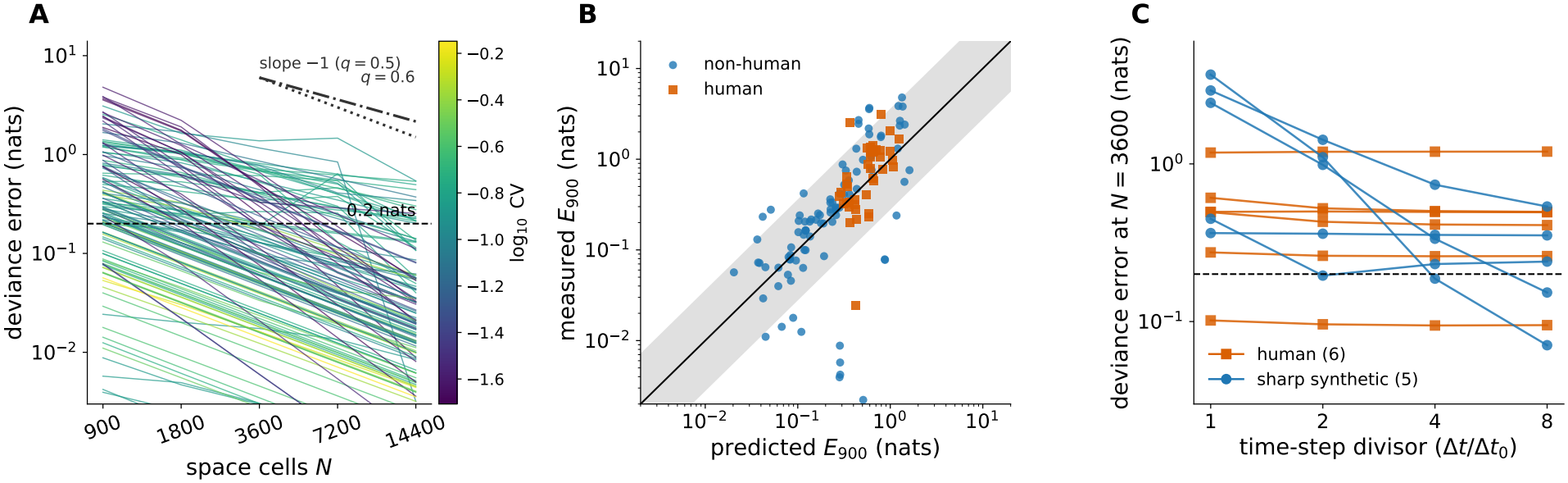
Convergence of the log-likelihood deviance with the number of space cells *N* and the time step, from a stored grid study of the engine. The deviance is the log-likelihood at a point minus its maximum; the error is the largest difference, over the points that decide an interval, from a reference limit (see text). **A**, error against *N* for each of the 134 regression cohorts, coloured by the Kaplan–Meier coefficient of variation (CV) of the death age. The dashed line is the 0.2-nat target. The dotted and dash-dotted segments show a contraction by a factor 0.5 and 0.6 per doubling of *N*. The error at *N* = 14400 is partly fixed by the extrapolation that defines the reference. **B**, measured error at *N* = 900 against the error predicted by the rule from *n* and CV; the line is equality and the grey band is *±*0.56 decades, the residual standard deviation of the regression. **C**, error at *N* = 3600 against the time-step divisor (1 is the production step), for the 6 human cohorts and the 5 sharp synthetic cohorts of the joint study; the reference there is the limit at one eighth of the step.

The time step matters for sharp cohorts and little otherwise. Halving the step at *N* = 7200 moves the deviance by a median of 0.05 nats on human cohorts but by 1.6 nats on the 26 cohorts with CV below 0.05. In the joint study the median error of the sharp cohorts at *N* = 3,600 falls from 2.4 nats at the production step to 0.24 nats at one eighth of it, whereas for human cohorts the step changes the error by at most 0.1 nats (Figure 4C). Refining *N* alone does not help a sharp cohort once the time error dominates, which is the reason for the step rule of Section 3.

##### What a user can read off

Compute the Kaplan–Meier CV of the death age and take *n* as the number of individuals given to the likelihood. The rule predicts the error at *N* = 900 as *E*_900_ = 10^−3.034^ *n*^0.428^ CV^−0.9^ nats and at *N* = 900 *·* 2^*k*^ as *E*_900_ *q*^*k*^ with *q* = 0.6. For *n* = 1000 and CV 0.2 the prediction is 0.08 nats, so the production grid suffices. For *n* = 10^4^ and CV 0.1 it is 0.38 nats at *N* = 900 and 0.14 at the *N* = 3,600 the rule then uses. For *n* = 10^5^ and CV 0.15 it is 0.70 nats, and 0.25 at the cap; for human cohorts of this size the measured median at the cap is 0.63 nats (above), because their contraction is slower than *q*. The prediction is a median with a spread: the regression residual has a standard deviation of 0.56 decades (a factor of 3.6), the measured error was within a factor of ten of the prediction for 93% of the cohorts, and above it for 66%. The ninth decile of the residual is 0.49 decades above the prediction.

##### Effect of the rule

At the grid the rule chooses, 76 of the 134 cohorts are within 0.2 nats (42 at *N* = 900) and 115 within 0.5 nats (83 at *N* = 900); the median error falls from 0.32 to 0.17 nats, at 1.57 times the CPU time. For non-human cohorts 66 of 94 reach the target (40 before); for human cohorts only 10 of 40 (2 before), with a median error of 0.40 nats and a maximum of 1.4. The cap and the rule’s *q* both limit them; a human cohort of *n* = 10^5^ needs *N* = 14400, which float64 conditioning does not allow.

##### Engine version

The study measured the engine as it stood on 3 October 2026, at the commit that introduced the *N* rule, using the grids and step stored in the benchmark records (step rule off). The handoff of version 1.0.1 lists the same rule constants and cap and states that the grid is a function of the data and these constants only; it also records that version 1.0.1 with its new switches off reproduces 1.0.0 exactly. It does not re-measure grid error, and it adds the graded early mesh and the scoped step rule, which this study did not test. The figures above are therefore measurements of the earlier engine, applied to 1.0.1 through the unchanged rule.

#### Current engine: Fokker–Planck against Langevin simulation

The same comparison was repeated for the current engine with the current Langevin sampler. For each cell, 25,000 death times were simulated and the Kolmogorov–Smirnov distance *D* to the engine’s survival curve was computed. The cells cover the four calibrated presets (mouse, dog, *E. coli*, human), a spread of CV = 0.1, 0.2 and 0.3 in each of *η, β, ε, κ* and *X*_*c*_ where the preset allows it, and the homogeneous case, with the simulator’s lower wall either clamped at zero or reflected. This gives 46 clamp cells and 8 reflect cells (17 for the mouse, 18 for the dog, 2 for *E. coli*, 17 for the human; the *E. coli* clamp rows are left out, see below). A cell passes if *D* is below the 5% point of the Kolmogorov distribution divided by 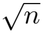, with the level split across the cells of its wall (Bonferroni): *D <* 0.0123 for clamp and *D <* 0.0107 for reflect. Each cell is run once, at a Langevin time step fixed beforehand from a convergence ladder so that the step’s own bias is at most a tenth of the threshold. All 54 cells passed (Figure 5). The largest *D* was 0.0079 for the mouse, 0.0081 for the dog, 0.0066 for *E. coli* and 0.0092 for the human, and no cell exceeded 0.75 of its threshold.

**Figure 5:**
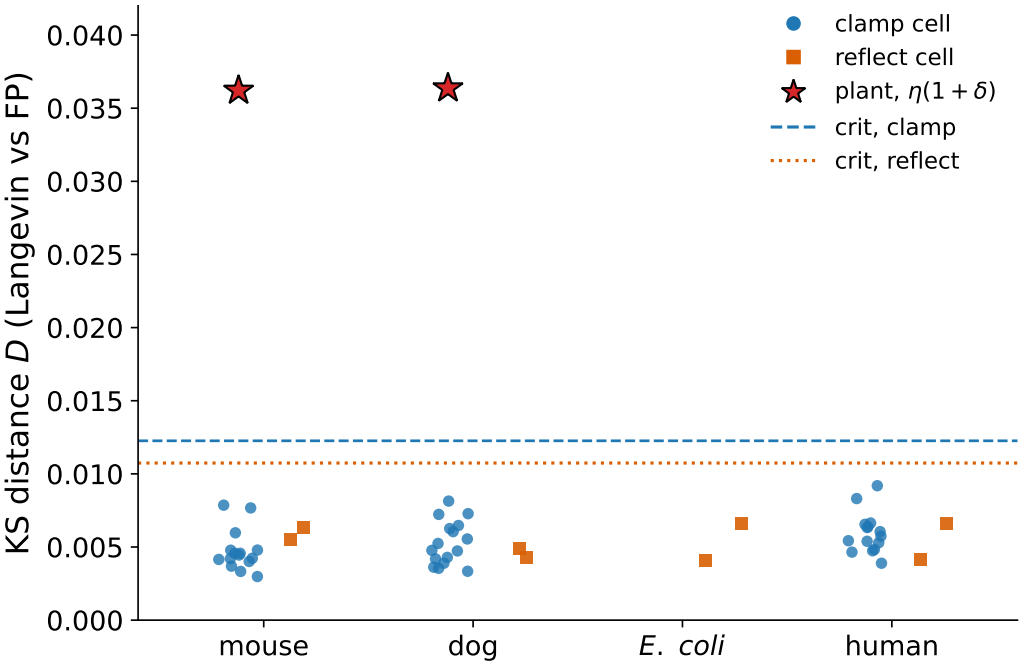
Kolmogorov–Smirnov distance *D* between 25,000 Langevin death times and the engine’s survival curve, one point per cell, grouped by preset. Blue circles: clamped wall (46 cells); orange squares: reflecting wall (8 cells). Dashed and dotted lines: the pass thresholds (0.0123 and 0.0107). Stars: cells in which *η* was deliberately shifted by 1.2% (dog) and 2.2% (mouse); these are meant to be rejected and are. The *E. coli* clamp rows are not tested.

A pass is informative only if the test could have failed, so each wall’s family contains a planted error. In two cells (the dog, homogeneous; the mouse, spread in *X*_*c*_) the Langevin sample was drawn with *η* increased by 1.2% and 2.2% respectively, a shift sized beforehand to be detectable at this *n*. Both were rejected, at *D* = 0.0364 and 0.0362, about three times the threshold. A second family of checks, for mixtures over two to three heterogeneous parameters, gives the same picture: all 6 cells passed (largest *D* = 0.0071 against 0.0105) and all 6 planted errors were rejected (*D ≥* 0.0192). The first run of this family failed one cell by a small margin (*D* = 0.0111); it was diagnosed as chance (the step bias and the reference were ruled out), and the second run, with fresh random numbers and the rule declared beforehand, is the one that passed; both are stored. Simulated *paths* (not only death times) agree with the engine at 11 clamp and 16 reflect test ages.

Three results are not passes. (i) The clamp does not agree with the engine for *E. coli* at any affordable step: the step ladder was run up to *m* = 568 substeps and the pooled step bias was still 0.0014 against a bar of 0.0012, so the *E. coli* clamp rows are excluded from the clamp family and only its reflect rows are tested. (ii) The step-size study that fixes these steps was stopped by its CPU cap, at 73.1 CPU-hours against a cap of 65, after 15 of its 18 cells; its status is “capped”. (iii) A separate test, that the mean score of the Langevin sample is zero at the truth, is recorded as “fail”: 4 of its 5 features pass, and the heterogeneity feature is not informative at 200 cohorts of 2,000 individuals, as for the earlier score tests above. This is a test of the likelihood gradient rather than of the survival curve, so it does not affect the comparison reported here. All of this concerns the simulator’s agreement with the engine on the presets; it says nothing about cohorts far from them.

### 7.2 Benchmark of the calibrator

#### Design

We tested the calibrator on a library of simulated cohorts (library v6) that the SR model itself generates: each cohort is a sample from Eq. (1) at known parameters, so the benchmark measures self-recovery and nothing else (Section 10). The library, every stored per-cohort record, the reports and an interactive explorer of the results are released with this paper (SI Section S5; Code and data availability), so that each number below can be recomputed and any cohort inspected. The library holds 2,408 cohorts in six *arms*: *pure* (homogeneous SR, no censoring; 1100 cohorts), *censor* (a fraction of individuals right-censored; 296), *hazard* (an added age-independent external hazard; 296), *window* (deaths observed only inside an age window; 292), *het* (a spread of thresholds *X*_*c*_ across individuals; 296) and *realfull* (simulated at the fitted parameters, sample size and censoring of real data sets; 128). The cohorts fall in four *groups*: main (1644), big-*n* (132), sharp, i.e. tightly clustered death ages (332), and an *n*-ladder of pure cohorts at fixed *δ/L* and graded *n* (300). Truth parameters are laid out on a grid of 7 values of *κ* from 0.01 to 10.0, crossed with combinations of *η, β* and *ε* that span a range of production-to-removal ratios; sample sizes run from *n* = 150 to *n* = 100000 and the recording interval relative to the lifespan scale, *δ/L*, from 0.0006 to 0.32. The full arm-by-group design is in Table S2 (SI).

A validity audit flags cohorts in which some death has zero probability mass at the SR-only truth on the fit grid: for arms generated with something the SR-only truth does not contain (an external hazard, a threshold spread) this happens by construction, so such cohorts are kept but not scored as coverage claims. The audit flagged 353 of the 2408 cohorts (14.7 %). The reference run of the calibrator covers the main and big-*n* groups, 1,776 cohorts (pure 688, hazard, window, het and censor 240 each, realfull 128), of which 232 are flagged invalid; the flagged cohorts are in the hazard, het and realfull arms, the arms with a feature the SR-only truth lacks. Sharp and *n*-ladder cohorts are reported separately. Every coverage figure below states its population and its denominator, the number of cohorts for which a closed interval was claimed.

#### Scoring

A fit returns for each of *η, β, ε, κ* a claim of one of three shapes: a closed interval (a *value*), a one-sided *bound*, or *no claim* (Section 4). We score each against the truth that generated the cohort. *Closed coverage* is the fraction of closed 95 % intervals that contain the truth, among cohorts with a closed claim; it is conditional on a claim being made, and the decline rate (share of cohorts with no claim) is reported beside it. One-sided bounds are scored separately. Binomial uncertainty is a Wilson 95 % interval [25]. We also report the median closed width in decades (dex, log_10_ units) and the median signed log_10_ error of the point estimate (bias). Coverage alone can be bought with width: a data-ignoring *null prior*, which always returns the whole search range, covers the truth in every cohort (closed *η* coverage 1.0). Widths and decline rates therefore carry the information about how much a method learned, and coverage must be read together with them. The release gate (GATE-V6) has five parts: G1, no arm loses calibration against the previous version; G2, no more truth-witnessed maximum-likelihood failures than the previous version; G3, pure-arm availability and accuracy no worse; G4, the diagnostic registry (6 passed, 10 warned, 0 failed); G5, integrity of the stored records. All five passed on the reference run (Table S6, SI).

#### Coverage on well-specified data

On the pure arm J’s closed 95 % intervals contained the truth for *η* in 617 of 644 cohorts (0.958; Wilson 0.940–0.971), for *ε* in 627 of 654 (0.959) and for *β* in 272 of 281 (0.968); H gave 0.953, 0.956 and 0.970 (Table 4, Figure 6A). The censor arm is equally close to nominal (J *η* 0.975, H 0.954). Median closed widths on the pure arm are 0.448 dex for *η* and 0.455 dex for *ε*, with a median signed error of 0.047 and 0.046 dex. Raw *β* is the weak quantity: its closed intervals are few (281 of 688 cohorts) and wide (median 3.29 dex), because *β* is tied to the unidentified *κ* (Section 5). H declines *β* more often than J (decline rate 0.054 against 0.0044 on the pure arm), so its *β* coverage is computed on fewer cohorts and is not comparable one-to-one.

**Table 4:** Closed-interval coverage of the truth (hits/cohorts with a closed claim) by arm, for the calibrator J and its external-hazard variant H, on the reference run (main and big-*n* groups, 1,776 cohorts). Nominal level 0.95. Wilson intervals, medians of width and bias, and decline rates are in Table S4 (SI).

|  | J |  |  | H |  |  |
| Arm | *η* | *β* | *ε* | *η* | *β* | *ε* |
|---|---|---|---|---|---|---|
| pure | 0.958 (617/644) | 0.968 (272/281) | 0.959 (627/654) | 0.953 (594/623) | 0.970 (263/271) | 0.956 (609/637) |
| censor | 0.975 (194/199) | 0.927 (38/41) | 0.975 (196/201) | 0.954 (188/197) | 0.907 (39/43) | 0.952 (179/188) |
| hazard | 0.076 (18/237) | 0.286 (2/7) | 0.053 (11/209) | 1.000 (178/178) | 1.000 (20/20) | 0.994 (170/171) |
| window | 0.553 (130/235) | 0.873 (48/55) | 0.329 (77/234) | 1.000 (181/181) | 1.000 (17/17) | 1.000 (173/173) |
| het | 0.159 (37/233) | 0.096 (13/135) | 0.057 (13/230) | 0.171 (36/211) | 0.145 (24/166) | 0.089 (18/203) |
| realfull | 0.439 (54/123) | 0.792 (42/53) | 0.366 (41/112) | 0.954 (83/87) | 1.000 (26/26) | 0.968 (61/63) |

**Table 5:** Claims of the worked example (95 % profile-likelihood intervals, stored fit, time unit days). The upper ends of *η, β* and *η/ε* are set by the prior box (*κ ≤* 300), not by the data.

| Quantity | Claim shape | Point | 95 % interval | Read as |
|---|---|---|---|---|
| *η* (day<sup>−2</sup>) | value | 3.58 × 10<sup>−5</sup> | [1.54 × 10<sup>−5</sup>, 2.15 × 10<sup>−4</sup>] | value; lower end from the data |
| *ε* (day<sup>−1</sup>) | value | 0.00237 | [8.13 × 10<sup>−4</sup>, 0.0158] | value |
| *β* (day<sup>−1</sup>) | bound | not reported | ≥ 0.0106 (upper end 132: box) | lower bound only |
| *κ* | no claim | not reported | — | not determined |
| *η*/*ε* (day<sup>−1</sup>) | value | 0.0151 | [0.0113, 0.0215] | value |
| *βr̄*/*η* (days) | value | 879 | [630, 1208] | value |

**Figure 6:**
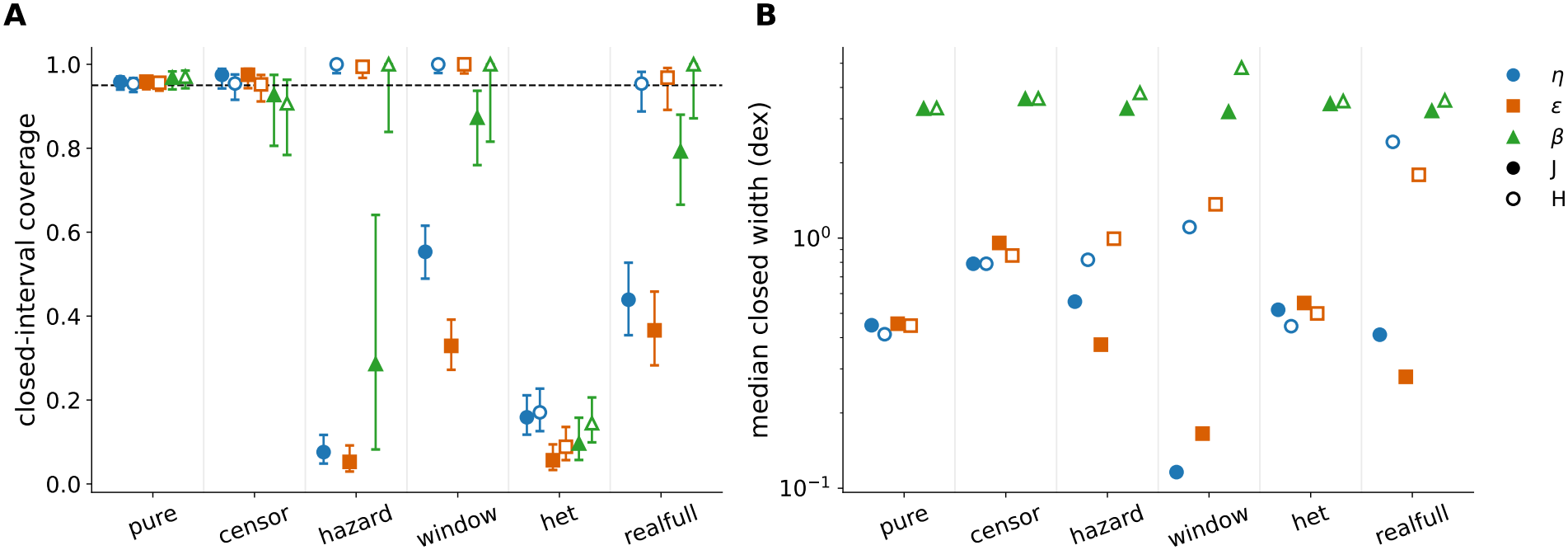
Benchmark of the calibrator on library v6 (reference run, 1,776 cohorts). **A**, closed-interval coverage of *η, ε* and *β* by arm for J (filled) and H (open); bars are Wilson 95 % intervals and the dashed line is the nominal 0.95. **B**, median width of the closed intervals (dex, log axis). Arms without closed claims are omitted; the number of cohorts behind each point is in Table S4.

#### Misspecification

Where the data violate J’s assumptions its coverage collapses: on the hazard arm J’s closed *η* intervals contained the truth in 18 of 237 cohorts (0.076), and *ε* in 0.053; on the window arm 0.553 (*η*) and 0.329 (*ε*). The variant H, which fits the external hazard and the observation window, restores coverage on these arms: *η* 1.0 and *ε* 0.994 (hazard), *η* 1.0 and *ε* 1.000 (window), and 0.954 against J’s 0.439 for *η* on realfull. The price is width and availability: median closed *η* width rises from 0.557 to 0.819 dex (hazard) and from 0.116 to 1.11 dex (window), and H declines *β* on 0.271 (hazard), 0.229 (window) and 0.531 (realfull) of cohorts. Neither variant models a spread of thresholds: on the het arm J’s closed *η* coverage is 0.159 and H’s 0.171, and both are far below nominal for *ε* (0.057 and 0.089). Heterogeneity of this kind is therefore not detected by coverage-based reading of the intervals; it must be checked on the data (Section 10).

#### Windowed fits (W)

W was scored on windowed cohorts of library v6, separately from the reference run above. The cohorts were split by sample size before the run, at *n* = 25,000; the split is the panel’s, not a measured change.

##### Small and medium cohorts

The 196 cohorts with *n <* 25,000 were generated at SR parameter grids (112) or planted at real life tables (84, of which 22 human). The closed 95 % intervals of W contained the truth for *η* in 172 of 175 cohorts and for *ε* in 158 of 160. The cut was fixed before the run, at the coverage that separates a true 0.95 from a true 0.88 given the number of claims (0.913 for *η*, 0.913 for *ε*); both were above it. As a second check, the true parameters scored more than 1.92 nats above W’s optimum on 0 cohorts. Coverage counts a closed claim whose upper end is the search box, and such an end cannot miss, so coverage must be read together with the upper ends, below. Where the data set both ends of the claim, the intervals covered the truth for *η* in 68 of 68 cohorts and for *ε* in 85 of 87; every *η* miss was a claim with its upper end at the box, lying above the truth.

##### Large cohorts

The 44 cohorts with *n ≥* 25,000 were synthetic cohorts at human life tables. They give too few closed claims to tell 0.95 from 0.88, so the pre-registered rule asks only that coverage did not collapse to 0.70. Closed intervals covered the truth for *η* in 31 of 32 cohorts (cut 0.822) and for *ε* in 28 of 29 (cut 0.819); the rule was met, and the truth beat W’s optimum by more than 1.92 nats on 0 cohorts. But the data did not set the upper end of most closed claims. For *η*, 28 of 32 were truncated above (14 at the search box, 13 widened by the profile walk, 1 below a point that the walk of the lead pair found inside the cut), and for *ε* 29 of 29 (13 and 16). The pre-registered limit was 0.10 of the closed claims. It was exceeded, so W warns (`W_LARGE_N)` on every windowed fit of 25,000 or more rows. Only 4 of the 32 closed *η* claims and 0 of the 29 closed *ε* claims had both ends set by the data. A widened end is not a limit: the only *η* miss and the only *ε* miss lie 0.28 and 0.31 dex above a widened end. The warning that follows is that an upper end of a W claim marked box-limited or widened must be read as “at least this”. The same holds below the split. In the cohorts planted at real life tables with *n <* 25,000, 56 of 67 closed *η* claims were truncated above, a share that does not differ from the large cohorts (Fisher *p* = 0.77); for *ε* the share was lower, 37 of 51 against 29 of 29 (*p* = 0.0014). The 22 human cohorts among them, planted at the same life tables as the large cohorts but with fewer individuals, truncate as the large cohorts do: 14 of 15 closed claims for *η* and 8 of 8 for *ε*. The life table, not the sample size, sets the share. Truncated upper ends are common at SR parameter grids too: 51 of 108 closed *η* claims and 36 of 109 closed *ε* claims.

The ratio *η/ε* closes where *η* alone does not. The combinations were scored on one cohort per cluster. On the small and medium cohorts *η/ε* was closed on all 54 and covered the truth on 52; 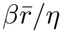 was closed on 21 (covering 20) and was an upper bound on 32, all of which covered. On the large cohorts both were closed and covered the truth, on 11 of 11 and 11 of 11; these counts are too small to show 0.95.

##### Cohorts at real data sets

The 20 cohorts of the realfull arm (12 human, 8 Drosophila) are not real data in the sense of an unknown truth. Each is generated from the SR model at parameters fitted to a real data set, on that data set’s window, at a design sample size from 400 to 100,000 (on the four cohorts of one fly data set the window removes no record). Each is therefore scored against the parameters that generated it, and the arm is reported, not gated. Closed intervals covered the truth for *η* in 17 of 18 and for *ε* in 16 of 16. Yet 18 of the 18 closed *η* intervals and 15 of the 16 closed *ε* intervals were truncated above. The data set the upper end of *η* on 0 of the 20 cohorts and of *ε* on 1.

##### Is the reported optimum the best point?

J keeps its optimum when a profile walk finds a better point by less than 1.92 nats, so the reported optimum can lie below the best point the fit saw. A pre-registered rule asked that W’s optimum score within 0.1 nats of the best point of H’s fit with the smallest hazard, and its stated consequence on failure was to withhold W. It failed, on 15 of 196 small and medium cohorts (largest gap 1.80 nats), 3 of 44 large cohorts (0.54) and 2 of 20 realfull cohorts (0.81). We waived the consequence after seeing the result: every gap was below 1.92 nats, so the claims, which are widened to include the best point, still contain it; the truth never scored more than 1.92 nats above W’s optimum; and a refit of one failing cohort per group found a gap of the same size. The window makes the gap more frequent. Of the 112 cohorts at SR parameter grids, W’s gap (to H’s fit at the smallest hazard) exceeded 0.1 nats on 11, and J’s gap (to the best point of its own fit), on its stored fit of the unwindowed twin of the same cohort, on 3 (Fisher *p* = 0.050); the two gaps are measured from different reference points. The optimum also depends on the machine on a human-size cohort. The refits above were made on a second computer, one per group (*n* = 10,000, 989 and 25,000). On the two non-human cohorts they matched the first computer to within 2*×*10^−10^ nats. On the human cohort the second computer found a log-likelihood 0.047 nats better, with *η* 5 % and *κ* a factor 5 apart. All 3 of 3 refitted optima lay inside the first computer’s claims; the second computer’s own claims were not recorded. Report the claims of W, not its point estimate.

##### Leverage

The drop-one leverage check (Section 7.5) raised 0 flags on the 209 W fits it could assess, when nothing was planted, of which 52 were flat-valley slides. It could not assess 47 of the 78 fits at human life tables. Its detection on windows was not tested.

#### Sharp cohorts and the *n*-ladder

On the 102 valid sharp pure cohorts J’s closed *η* intervals contained the truth in 73 of 74 (0.986); the flagged sharp cohorts form a defect panel and are not scored as coverage. On the *n*-ladder (300 pure cohorts at all *κ* values and *n* between 150 and 10,000) closed *η* coverage was 0.979 (284 of 290) and closed *ε* coverage 0.973 (290 of 298). Coverage thus stays near nominal across sample sizes; the cost of small *n* and sharp death ages is width, not miscoverage. The variant H was not run on these two groups, so its coverage there is not known (Section 10).

#### One-sided bounds

When a closed interval is not available the calibrator may still claim a bound. Pooled over all arms of the reference run (1,776 cohorts; *not* per arm), J’s one-sided claims cover the truth for *η* in 0.895 of cases, *ε* in 0.735, *β* in 0.71 and *κ* in only 0.534 (242 of 453 bounds), against 0.966, 0.955, 0.98 and 0.969 for H. J declines *κ* in 0.74 of cohorts. These bounds are not reliable for J on misspecified arms, and *κ* and raw *β* should not be reported as estimates (Section 5).

#### Cost

A J fit took a median of 1106 CPU-seconds per cohort and the J reference run 970 CPU-hours in total; the H run took 1834 CPU-hours, a median per-cohort ratio of 2.07. The J fits ran on five processor models (1433 of 1,776 records off the reference model; Section 9).

### 7.3 Identifiability in the benchmark

Section 5 claims that the survival data pin *η, ε* and the mean removal 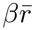 and leave *κ* on a ridge. Three stored studies test it: the likelihood along *κ* on a panel of simulated cohorts, the calibration cost of pinning *κ* (the kfix variant), and how often the released calibrator declines to report *κ* on the reference run. The first two were run on earlier versions of the benchmark library (v1 and v5) than the reference run of Section 7.2 (v6); Figure 7 says which.

**Figure 7:**
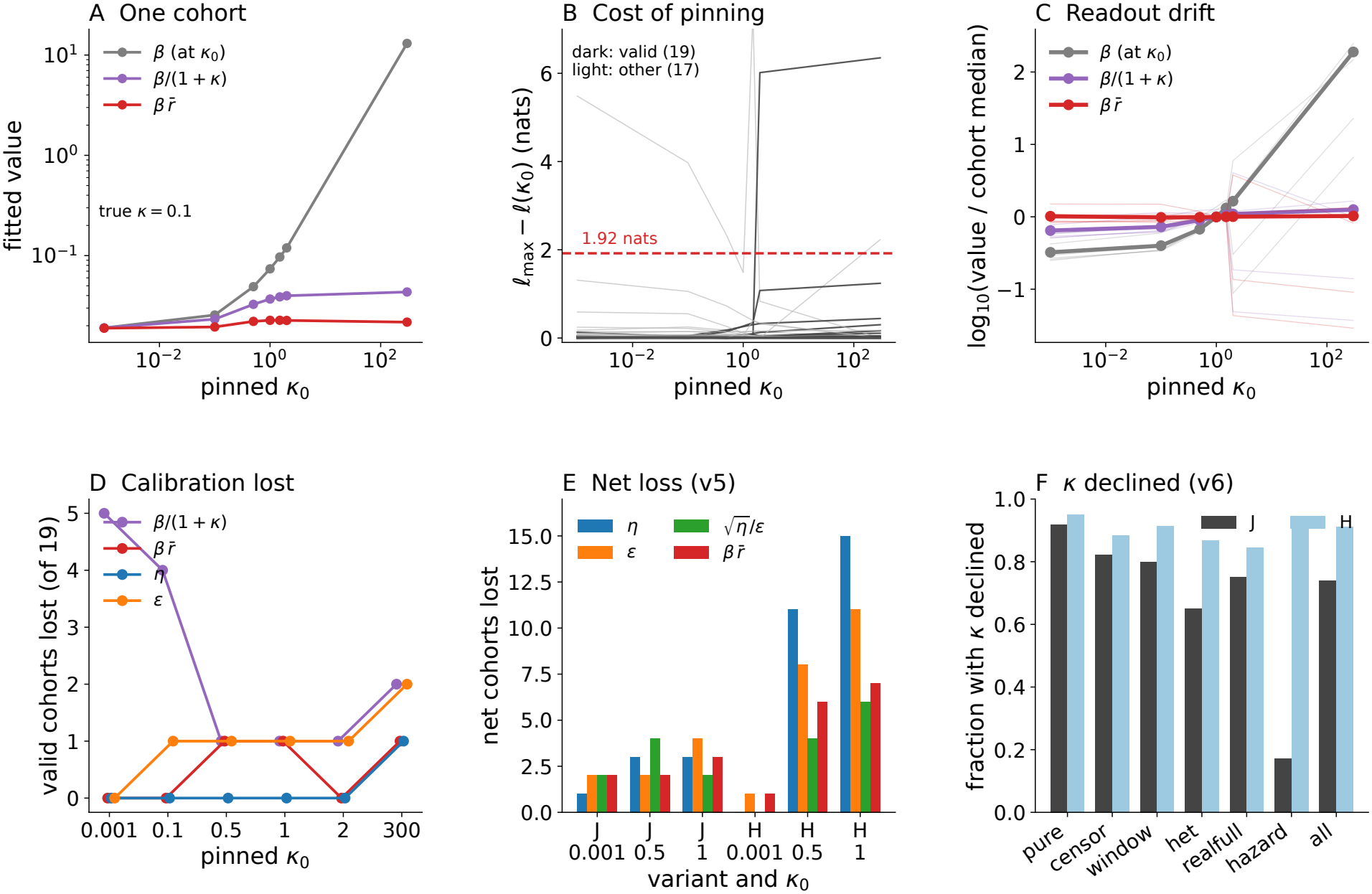
Identifiability in the benchmark. **A**–**D**, panel of 36 pure cohorts (kfix 0.1.2 on library v1), *κ* pinned at seven values *κ*_0_. **A**, fitted *β* (grey), *β/*(1 + *κ*_0_) (purple) and 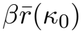 (red) for one valid cohort with true *κ* = 0.1; the last is nearly constant while raw *β* moves by about three decades. **B**, log-likelihood below the best slice for each cohort (dark: the 19 valid cohorts); the dashed line is 1.92 nats. Spikes are slices where the optimiser appears to have stopped at a worse local optimum. **C**, value of each read-out relative to the median over slices, on the 13 valid cohorts whose median mean removal is at least 10^−3^ (thin: cohorts; thick: median). **D**, valid cohorts lost against the free-*κ* fit (of 19). **E**, net cohorts lost against the free-*κ* calibrator on the medium tier (library v5; *J*: 94 paired cohorts, *H*: 97, with 50 for the two combinations), for the three released pinned values. **F**, fraction of cohorts of the reference run (version 1.0.1, library v6, 1,776 cohorts) for which *κ* is declined, by arm.

#### The likelihood along the ridge

A panel of 36 pure cohorts simulated from the SR model with true *κ* between 0.1 and 10 (19 of them passing the library’s validity audit) was fitted on library v1 with *κ* pinned at each of 7 values from 10^−3^ to 300, the other three parameters free. On 18 of the 19 valid cohorts the maximised log-likelihood of every slice lay within 1.92 nats of the best (Figure 7B): the data cannot choose between values of *κ* that span more than five decades. The exception has a slice that is 6.4 nats below the best; there the optimiser stopped at a worse local optimum for one pinned value (a stale optimiser stop of the kind noted for the free fit), so the likelihood of that slice is a lower bound on its true value. Along the slices, raw *β* moved by a median of 2.77 decades, the removal at the threshold by 0.295, the mean removal 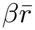 by 0.032, and *η* and *ε* by 0.003 (Figure 7A,C). The drift of *β/*(1 + *κ*) is close to the factor of 2 that Eq. (9) gives for its range (0.30 decades).

#### What pinning costs

The kfix variant pins *κ* = *κ*_0_ and reports *β* as “*β* at *κ*_0_” and the mean removal 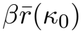 it declines *κ* on every cohort. Against the free-*κ* calibrator on the panel, the calibration lost is small for *η, ε* and 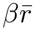 at every *κ*_0_ and largest for the removal at the threshold, which is lost on 5 of the 19 valid cohorts at *κ*_0_ = 10^−3^ (Figure 7D). On the medium tier of library v5 (paired cohort by cohort with the free-*κ* run of the released calibrator), pinning *κ*_0_ = 10^−3^ in the released calibrator J lost a net of 1 cohort of 94 for *η*, 2 for *ε* and 2 for 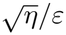 and for the mean removal, gained none on *η, ε* or 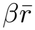, and used 0.54 of the CPU time of the free fit (Figure 7E). This was within the acceptance envelope set before the run. A pinned value far from the truth costs more: at *κ*_0_ = 1 the net loss was 3 for *η* and 4 for *ε*. The variant with an external hazard (H) is more sensitive: at *κ*_0_ = 10^−3^ it lost a net of 0 for *η* and 1 for *ε*, but at *κ*_0_ = 0.5 it lost 11 for *η* and 8 for *ε* of 97 cohorts, and at *κ*_0_ = 1 15 and 11, which the acceptance rule classed as a loss. This is why 10^−3^, which is also the saturating limit 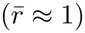, is the recommended pinned value. Reading removal at the threshold costs more than reading the mean: in the earlier kfix study, on 151 valid medium cohorts pinned at *κ*_0_ = 1, 21 lost calibration for *β/*(1 + *κ*) against 5 for 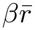, 5 for *ε* and 3 for *η*, with none gained for the removal quantities.

These figures come from earlier versions of the benchmark library (v1 for the panel, v5 for the released pinned variants); the pinned variants were not rerun on library v6, the benchmark of Section 7.2 (Section 10).

#### How often *κ* is declined

On the reference run the released calibrator declined *κ* (no claim, not even a bound) on 1314 of 1,776 cohorts, 74 %, and on 92 % of the pure arm (Figure 7F); the exception is the arm with an external hazard, where it declined on only 17 %. Variant H, which fits an external hazard, declined on 91 %. Where it did report a bound, the bound was not a 95 % bound: pooled over all arms the one-sided *κ* bounds of J covered the truth in 53 % of cases and the one-sided *β* bounds in 71 %, and those of H in 97 % for *κ* (the reference run is described in Section 7.2; the pooled figure includes misspecified arms). The identified quantities of Section 5 are the ones that carry the calibration.

The released calibrator does not store its profile along *κ* in the records of the reference run, so the ridge is drawn from the pinned-variant panel on library v1 (Figure 7A–C) rather than from v6 cohorts.

### 7.4 Group comparisons

#### The effect likelihood

The engine with age segments (Section 3) reproduces the calibrator’s own likelihood on 26 control cohorts of the NIA Interventions Testing Program to 1.4 *×* 10^−8^ nats per individual, and an independent piecewise implementation to 1.2 *×* 10^−12^ nats per individual, for changes of *η, β, ε, κ, A, X*_*c*_ and *h* in arms that include a treatment started and stopped in mid-life. Its exact gradients agree with finite differences to a relative 2.9 *×* 10^−9^. A threshold change that starts at birth can be computed either with a threshold segment or by the rescaling of Section 2; the two agree to 3 *×* 10^−15^ nats per individual. For a change that starts at *t*_0_ *>* 0 they differ by 0.019–0.052 nats per individual, because the rescaling also rescales the damage accumulated before *t*_0_. Late threshold changes are therefore always computed with the segment.

#### Recovery with independent individuals

A pre-registered recovery study simulated arms and controls at the designs of the Interventions Testing Program, with independent animals, from a null and from single-parameter and two-parameter truths, and applied the procedure of Section 6 with the reference fixed at its fit.

- Nominal 95 % profile intervals for the multiplier covered the truth in a fraction 0.946 of 7750 intervals.
- At the asymptotic Šidák threshold, the null was rejected in a fraction 0.017–0.027 of replicates, depending on the number of arms pooled, i.e. at or below the nominal 0.05.
- A single-parameter truth was identified correctly in a fraction 0.49 of replicates with one arm, rising to 0.58, 0.69 and 0.78 with two, four and eight arms that share the change. Two-parameter truths were identified in only 0.07–0.16 when each arm had its own effect size.
- Naming the group instead of the parameter (production *{η, A}*, removal *{β, κ}*, noise and threshold *{ε, X*_*c*_*}*; Section 6) raised the share of correct answers for single truths from 0.31 to 0.49 with one arm at a weak effect (expected 2Δ*ℓ* = 4), from 0.62 to 0.76 with eight arms, and from 0.68 to 0.82 with one arm at an effect that moves the median lifespan by 15 %. Most of the gain comes from *η* confused with *A* and *κ* with *β*. Removal is the weakest group: with eight arms at the weak size its right-group rate was 0.54–0.58, against at least 0.64 for the other parameters.

#### Pooling arms to identify pairs

A second simulation study asked how many pooled arms, and of what kind, make a two-parameter change identifiable. Two ITP arms served as bases, each with its own control, which was refitted in every replicate. Five pair truths were simulated, and eight arms were pooled in three designs (each pair member moving the median by about 7.5 %): arms spread over four dosing ages with one shared effect size, the same with a separate size per arm, and eight repeats at one dosing age with separate sizes (30 replicates per cell, exact fits).

- Spreading the arms over dosing ages with one shared size was the best design. It named *A* + *ε* in 0.73–0.87 of replicates (at most 0.33 with repeats), *A* + *X*_*c*_ in 0.50–0.87, and *η* + *A* in 0.43–0.50.
- Production against removal did not separate: *η* + *β* was named in at most 0.10 of replicates under any design, about the rate of a random choice among the candidate pairs.
- At the level of groups, the best design named the set of changed groups in 0.59–0.61 of replicates, and at least one changed group in at least 0.967 for every truth.

A pair can thus be named from pooled data, but only from a design built for it, and production against removal could not be separated at eight arms. A single arm of a typical mouse lifespan study can therefore usually tell *that* survival changed, but often not *which* parameter changed. This is why condition 6 of the naming rule asks for recall and precision at the study’s own design.

#### The analytic shortcut

The expected log-likelihood gap *D*_*pq*_ (Section 6) was checked against recovery simulations on 168 design cells, totalling 5450 simulated replicates. *D* and the simulated confusion rate were correlated as expected (Spearman *ρ* =-0.66). In all 118 cells with *D ≥* 9 the confusion rate was at most 0.15 (0 violations).

#### Clustered individuals

One pre-registered simulation study used clustered individuals: a fly dietary-restriction design with flies housed in cages and cage effects at the measured between-cage variance.

- Dividing the likelihood-ratio statistic by a Pearson dispersion *ϕ* and comparing it with *χ*^2^ rejected the null in 41 of 250 null replicates, a fraction 0.164 (Wilson 95 % interval 0.12–0.21), against a nominal 0.05.
- The spread of the estimated multipliers across replicates was larger than the *ϕ*-widened intervals imply: those nominal 95 % intervals would cover the truth in only about 0.7–0.85 of replicates. The bias of the estimates was at most 0.008 in log_10_.
- With the null threshold calibrated by simulation instead, the one truth simulated in full (a production change) was recovered with recall 0.84; precision could not be assessed, since no other truth was simulated at that design.

Design-effect scaling is therefore not a substitute for a calibrated threshold when individuals share cages, vials or plates, which is the basis of the recommendation in Section 6.

### 7.5 Leverage check

#### The rule

After each fit the calibrator ranks the individuals by the first-order shift that dropping them would cause in log *η*, log *ε*, log(*η/ε*) and log 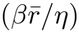, refits the cohort without the top-ranked individual (twice: the calibrator’s own first fitting stage, and the optimiser started at the reported estimate), and compares the refit with the reported estimate on the reduced cohort’s own likelihood. The cohort is flagged when one of the four quantities moves by more than 1.5*× and* the refit gains more than 1.92 nats, the one-parameter 95 % threshold. A larger move at a smaller gain is reported as a slide along a flat likelihood ridge, not a flag. The check never changes the estimate or the intervals.

#### Nulls

If no individual is influential, the check should not flag. It flagged none of 12 held-out cohorts of the benchmark library (*n* = 1,000), none of 47 small cohorts (*n* = 150), and none of 18 twin cohorts, 0, 0 and 0 flags; the exact binomial one-sided 95 % upper bounds on the false-flag rate are 22 %, 6.2 % and 15 %. A pilot panel of 26 cohorts of 1,000 to 100,000 individuals also gave 0 false flags. The size of the null is what limits these bounds: with 12 cohorts the rate cannot be shown to be below about a fifth. The second criterion is needed. Dropping one individual moved one of the four quantities by more than 1.5*×* on 6 of the 12 held-out cohorts and on 40 of the 47 small cohorts, with a likelihood gain below 1.92 nats: a move along a flat ridge, not influence. In the pilot panel these slides were all moves of the removal combination 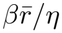, which is where the ridge acts.

#### Planted individuals

To measure power, a single death was added to simulated cohorts. A death at age zero, which the model assigns negligible probability, was flagged in 5 of 6 replicates at *n* = 100, 6 of 6 at *n* = 300 and 6 of 6 at *n* = 1000. A planted death late in life, which moves the fit less, was flagged in 5, 6 and 4 of 6 at the same sizes, so the power for a late individual is not monotone in *n* in this small experiment.

#### Overhead

On the pilot panel the check added a median of 8.7 % to the fit’s CPU time (ninetieth percentile 19.6 %).

#### Limits

The check runs in the released calibrator both without (J) and with an external hazard (H), but its error rates were measured for J only, on cohorts simulated from the model, and not separately on cohorts in which removal is strongly identified. (i) It drops one individual, so a cluster of similar early deaths acting together is not seen: removing one of them moves nothing while the others remain. (ii) Its error rates are measured on a few dozen cohorts at the sizes above; the ratio 1.5 is a convention that was measured, not calibrated. (iii) On very large human cohorts with parameters at the edge of the search box the refit cannot move from the reported estimate, and the check returns “not assessed”. (iv) The convergence of the refit could be checked for only 22 of the 47 small null cohorts, because the stored acceptance records of the rest do not hold the estimate. It checks fits of single cohorts; the effect fits of Section 6 (a multiplier within a pair of groups) have no drop-one check and are outside its evidence.

## 8 Worked example

We fit one public cohort end to end: the control females of the genetically heterogeneous UM-HET3 mice of the NIA Interventions Testing Program [26], cohort C2016, three sites pooled (Mouse Phenome Database, project ITP1; the pooling rule was fixed before the fit). The input is a two-column table of death or removal age in days and an event indicator (1 = death, 0 = censored): 304 individuals, 303 deaths and 1 individual removed alive at day 557 (Figure 8). Deaths are recorded to the day, so *δ* = 1. The fit is one command,

**Figure 8:**
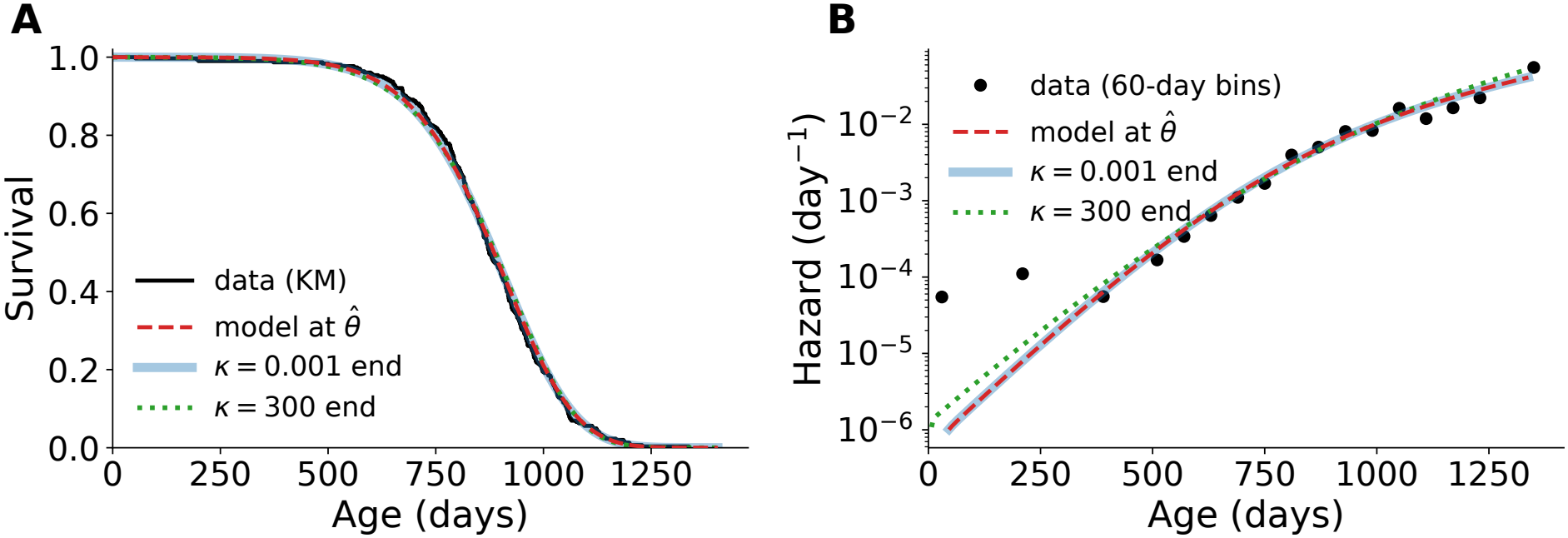
Data and fitted model of the worked example (UM-HET3 control females, cohort C2016, *n* = 304). **A**, Kaplan–Meier survival of the data (solid) and the model’s survival curve at the stored maximum-likelihood estimate 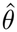 (dashed), computed by one evaluation of the engine, and at the two ends of *κ*’s range recorded by the refit: points within 1.92 nats of the best fit at *κ* = 0.001 (wide pale line, under 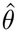) and *κ* = 300 (dotted), the two edges of the prior box. **B**, the data’s hazard in 60-day bins (deaths divided by days at risk) and the model hazard at the same three points. The two leftmost points hold the 3 deaths of the first year.

~~~
sraging fit-cohort --csv itp_c2016_het3_control_female.csv --delta 1
~~~

which runs the default calibrator, `profile_jax2` 1.0.1, with the two combination claims and the leverage check (the numbers below are those of the run stored with the package’s examples). For this paper we reran the command with the package code of tag `v0.1.0`, which the released tag `v0.1.1` keeps unchanged: none of the 37 numbers compared (the estimates, the log-likelihood, every claim’s shape and ends, the two combination claims and the leverage verdict) changed in any digit, and the rerun also records the ends of *κ*’s range (below). Figure 8 overlays the model on the data: the fitted survival curve follows the Kaplan–Meier curve over the whole lifespan, and the model hazard follows the data’s hazard over three orders of magnitude, except for the 3 deaths of the first year, which are more frequent than the model predicts.

### Reading the output

*η* and *ε* are values with finite intervals, about an order of magnitude wide. The point estimates of *κ* and *β* are not reported as estimates: the profile of *κ* is flat over the whole prior box, so the fit prints a representative *κ* and no claim, and *β* moves along a ridge with *κ*. The fit records how far the ridge reaches (the key `kappa\_ends` of its diagnostics, which `sraging’s` overlay plot draws): points within 1.92 nats of the best fit lie at both edges of the box, *κ* = 0.001 and *κ* = 300. From one end to the other *β* grows about 3,000-fold and *η* and *ε* grow 4.5- and 4.7-fold, while *η/ε* moves only from 0.0151 to 0.0142, inside its interval. The model curves at the two ends differ in survival by at most 0.01, and their hazards are within a factor 1.2 of each other from day 444 on, the ages of the central 98 % of the model’s deaths (Figure 8); before that, where the hazard is about 10^−4^ per day or less, they differ by up to a factor 2.1. The data constrain *β* only through its lower end and through the mean removal 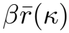 the combination 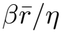 is a value, 879 days (630–1208), which against the cohort’s lifespan scale *L* = 872 days is a ballistic score 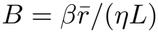 of 1.01 (0.72–1.38). *η/ε* is also a value. The coverage of the two combination claims was measured for version 1.0.1 on the previous benchmark library only (Table 2, note c; Section 10).

### Leverage

The check removes the individual with the largest one-step influence (a death at day 53) and refits. The four quantities *η, ε, η/ε* and 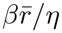 move by up to a factor 2.18, but the refit gains only 0.51 nats, below the 1.92 nats of the flag rule (factor 1.5 and 1.92 nats together are required), so the verdict is a flat-valley slide, not a flag; the two combination claims move by at most 1.21. No warning fired.

### Cost

In the stored run the fit took 2084 CPU-s (in the rerun 1711, on the same laptop); the combination claims cost 2.6 times that and the leverage check 6.4 % of it, for a total wall time of 8 086 s on one laptop process.

## 9 Software and reproducibility

### Package

The likelihood engine, the calibrators and the cohort generator are in `sraging`, a Python package pinned to Python 3.14, JAX 0.11.1 [27], NumPy 2.4.3 [28] and SciPy 1.17.1 [29], with double-precision arithmetic throughout. A locked environment is built with `uv sync`. The command line is `sraging fit-cohort` (Section 8); the same fit is available from Python as sraging.fit_cohort. Every result file records the package commit, the calibrator name and version, the numerical settings and the host.

### Frozen calibrator versions

A calibrator version is frozen at the commit that produced it, and `sraging` holds a port that is meant to be identical to it bit for bit, not merely close. The reference code of each version is kept as an oracle snapshot, and three kinds of check tie the port to it. First, the compiled likelihood programs of the port and of the oracle are identical on 40 of 40 test cohorts, and 240 of 240 output arrays agree byte for byte. Second, 7 complete fits of the 1.0.1 calibrator, port against oracle, gave 0 differences. Third, every deliberate difference from the earlier reference (version 0.3.3), and every known defect that is kept on purpose, is entered in a divergence register with the test that pins it. The register in the released version (tag v0.1.1) has 72 entries: 27 defects ported as they are, 37 deliberate divergences and 8 inputs that are refused. The generator is deterministic: 2410 cohorts had identical digests on two runs.

### Tests

The last stored whole-suite run on the oracle’s snapshot host (October 29, 2026) passed 949 unit tests, 497 parity tests and 131 tests on stored acceptance results. For the release the unit and parity tests were rerun at the tag on the same laptop, after an update of its operating system (macOS 26.7.3; the snapshots were taken under 26.5.2). Of 2,493 tests, 1,958 passed and 532 were skipped, 529 of them because byte identity with the oracle is claimed only on the snapshot host; the parity comparisons were therefore not repeated. The other 3 failed on the same host check, raised inside the test instead of as a skip. The logs are in the release (`test_results/`, listed in `TESTS.md`).

### Host dependence

Bit identity holds on one host with one pinned environment, and only there; the oracle comparisons above were run on one host. Across hosts the last digits of the likelihood differ, and an optimizer or a profile walk that stops at a flat ridge can end elsewhere. A platform study refitted 33 cohorts with the same code and inputs on 7 CPU models and a laptop (version 1.0.0): the median log-likelihood spread among runs was 1.3 *×* 10^−4^ nats, but on large human life tables the claim shape changed for *η* on 4 of 20 cohorts, for *ε* on 5 and for *β* on 3, while the other 13 cohorts changed shape for no parameter (0 changes). Such cohorts should be fitted and reported on one declared host.

### Runtime

Over the 1,776 benchmark cohorts the default calibrator took a median of 1106 CPU-s per fit (970 CPU-h in total); wall time ranged from 4.5 min to 5.5 h. The long fits are the sharp cohorts, whose tightly bunched lifespans force a fine time step. The combination claims and the leverage check add to this (Section 8).

## 10 Limitations

### Self-recovery only

Every benchmark cohort was generated by the SR model itself. The benchmark therefore measures how well the calibrator recovers SR parameters from SR data; it says nothing about whether the model describes a given organism. Model adequacy has to be judged on each data set (fit by eye, observed against expected deaths, leverage).

### Sharp cohorts

When deaths are tightly clustered in age (coefficient of variation of the death age below 0.05), the time step must be very small and fits take hours. Coverage stays at nominal (closed *η* intervals covered the truth on 132 of 133 pure sharp cohorts), but the intervals are wide: median closed width 1.50 decades for *η* and 2.42 for *ε. η* has no upper end on 38 of 171 such cohorts. Raw *β* is closed on only 4; its upper end is otherwise set by the bound on *κ*, not by the data, and removal must be read from 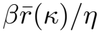.

### Fine time resolution

Recording resolutions below about 6 × 10^−4^ of the lifespan scale were not benchmarked. This excludes, for example, *E. coli* lineages recorded every few minutes.

### Human life tables

On large human cohorts the upper ends of the *η, β* and *ε* intervals are often set by the search box rather than by the data, and must be read as “no upper limit”. The claim shapes can also differ between processors (Section 9). The grid rule also under-refines large human life tables: their grid error contracts more slowly than the rule assumes, and at the grid it chooses only 10 of 40 measured human cohorts were within 0.2 nats (Section 7.1). The homogeneous model does not pin *ηL*^2^ for human life tables; a heterogeneous fit is not part of the released calibrator.

### External hazard

The variant with a constant external hazard (H) recovers *η* and *ε* on data with external deaths, but *h* itself is a nuisance parameter: it is not truth-scored, it can stay at its starting value, and on sharp cohorts with a hazard H’s likelihood was up to 13.6 nats off at the truth (measured on the previous library version). H’s coverage was not measured on the sharp and *n*-ladder cohorts of the benchmark. *h* is never reported as an estimate.

### Windowed fits

The windowed calibrator W (Section 4) was scored on synthetic cohorts and on cohorts simulated at real data sets, all from library v6 (Section 7.2); no window-only cohort with an unknown truth was scored, and the 52 sharp windowed cohorts of the library (cohorts with a narrow spread of death ages) were not tested. Its upper ends are often not set by the data: they sit at the search box or were widened after the profile walk stopped short, in most closed claims at human life tables, in a large share of the cohorts planted at real tables below *n* = 25,000, and in about half of the *η* claims at SR parameter grids. They must be read as lower bounds on the interval’s end at every sample size. The warning that W gives is keyed to *n ≥* 25,000, and below that the claim labels are the signal. W’s reported optimum can lie up to 1.92 nats below the best point the fit saw; against H’s fit at its smallest hazard it fell short by up to 1.80 nats. The pre-registered rule on this gap failed, and its consequence, withholding W, was waived after the result (Section 7.2). On a human-size cohort the optimum differed between two computers, and the second computer’s optimum lay inside the first computer’s claims (its own claims were not recorded); the claims, not the point estimate, should be reported. All gate fits ran on one CPU family (AMD EPYC). The drop-one leverage check was not tested for detection on windows. H’s window in sraging was compared with the frozen calibrator on two windowed cohorts, where the fits were equal, but its claims were not scored again on the benchmark; H’s coverage on the window arm (Section 7.2) is that of the frozen calibrator. The window is one per cohort: per-individual entry ages are refused. The earlier envelope fit W0 reports a range over a coarse grid instead of a profile interval, and its coverage of the truth has not been measured. Results that rest on W0 should be read as provisional until they are compared with W on the same data.

### Pinned *κ*

The recommended pinned value *κ*_0_ = 10^−3^ rests on earlier versions of the benchmark library (v1 and v5). The pinned variants were not rerun on library v6, which has more cohorts, sharp cohorts and a different *κ* grid.

### Heterogeneity

The released calibrators assume one homogeneous population. Benchmark cohorts with a spread of thresholds are misspecified for every variant, and their coverage is far below nominal (Section 7.2). A heterogeneous likelihood exists in the engine but is not yet validated for calibration.

### Combinations

The identified combinations 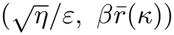 were scored against the truth for version 1.0.1 only on 94 cohorts of the previous benchmark library, through a twin of the calibrator that also reports their intervals (Table 2, note c). On the v6 benchmark only their point errors are measured; their coverage there will be added in an update.

### Leverage check

The drop-one check’s false-flag rate and power were measured for J only, on a few dozen cohorts of independent individuals simulated from the model (Section 7.5). They were not measured for H, for windowed fits, or separately for cohorts in which removal is strongly identified. A cluster of similar early deaths is not seen by a check that drops one individual, and the effect fits of Section 6 have no drop-one check.

### Group comparisons

The naming rule of Section 6 has measured error rates only for independent individuals and for one design with individuals housed in cages (Section 7.4). Its seventh condition, the per-group cost of the joint fit, was added after the studies above had been analysed; its simulated bars have not yet been measured in any study, so where it is applied the conservative *χ*^2^ bound is used. No simulation has yet calibrated the naming rule (conditions 2–7) for individuals housed together (mice or mosquitoes in cages, flies in vials, worms on plates) in designs with few such units of unequal size per group, or many small groups of units. Until it has, labels from such designs that rest on design-effect scaling may have a false-positive rate above nominal, as the fly study found (Section 7.4), and should be read as provisional. This calibration will be added in an update of this paper. Results from other designs carry the uncertainty of that calibration.

## Code and data availability

Everything needed to run the methods described here and to check their validation, including the frozen calibrator versions that studies citing this paper used, is released in one public repository, `sr-calibration` (https://github.com/NavehRaz/sr-calibration; code, BSD 3-Clause licence; release 0.1.1: doi:10.5281/zenodo.25157015), with a linked data record (CC BY 4.0; version 0.1.0: doi:10.5281/zenodo.24555552), both archived at Zenodo. This paper describes release 0.1.1, which contains `sraging` at tag v0.1.1. It is release 0.1.0 with ten test-data files that 0.1.0 lacked, and it uses the same data record. Each release is a version with its own DOI, and doi:10.5281/zenodo.24556079 always resolves to the newest release. A study cites the version it used (SI Table S7 maps each study to its version), and later versions add to the same record rather than replacing it.

- **Software**. The `sraging` Python package at a tagged release: the likelihood engine, the default calibrator (`profile_jax2`, version 1.0.1), the leverage check, the cohort generator and the command-line interface used in Section 8, with its unit, parity and acceptance tests and their stored results.
- **Frozen calibrators**. The calibrator packages exactly as the studies ran them, with their version locks: `mle_profile_jax2` and `mle_profile_jax2_h` 1.0.1 (including the fit window of H), the *κ*-fixed variant, and version 1.0.0 for results produced with it.
- **Group comparisons**. The engine’s age segments, on which every effect model of Section 6 is built, are part of `sraging`. The group-comparison code that each study ran is released with that study.
- **Tests**. A file at the top of the repository (`TESTS.md`) lists every test reported in this paper, with what it checks, where its stored result is and how to rerun it, and gives the result of a rerun of the `sraging` unit and parity tests at the released tag.
- **Benchmark (data record)**. The synthetic cohort library (v6, 2,408 cohorts), the stored per-cohort calibration records, the *κ*-fixed panel, the reports and the interactive results explorer, from which every coverage, error and cost figure in Section 7 can be recomputed (SI Section S5).
- **Benchmark harness**. The code that generates the library, runs a calibrator on it and scores the records.
- **This paper**. The scripts that produce every figure, table and number from the stored records, and the check that re-extracts each printed number from its source (`verify_claims.py`). Both run from the release. Some numbers come from files that are not public in this version (the studies’ own files, those of related projects, and working notes); the check lists each of them with the reason and the recorded checksum of its source.
- **Worked example**. The cohort in Section 8 is public NIA Interventions Testing Program data [26].

The windowed fit W is in `sraging`. Future versions are planned to bring the group comparisons into `sraging` itself, after their own validation, together with a graphical interface and user documentation.

