## Supplementary information for "Calibrating the saturating-removal model of aging from survival data: exact likelihood, identifiability and intervention effects"


#### S1 Algorithms

The three procedures below are the likelihood evaluation (Section 3), the calibrator (Section 4) and the profile walk with its interval. Fixed values are in Table S1. The parameter box is in the time unit of the data.

##### S1.1 One likelihood evaluation

Input: $\theta = (\eta, \beta, \varepsilon, \kappa)$ (and $h$, and age segments if used); the prepared cohort $(a_i, d_i, q_i)_{i \leq n}$ with resolution $\delta$; the grid $(L, N, \tau_{\max}, \Delta\tau, \text{mesh})$.

1. Compute $\rho_\eta = L^2\eta$, $\rho_\beta = L\beta$, $\rho_\varepsilon = L\varepsilon$ and the removal rate $r_j = \rho_\beta y_j/(y_j + \kappa)$ at each of the $N$ cell centres $y_j = (j + \frac{1}{2})/N$.

2. Initialise $p^0$ as all mass in the first cell, $S^0 = 1$, $F^0 = 0$.

3. For each step $n = 0, 1, \ldots$ of the mesh (graded start, then uniform):

   (a) set the segment parameters of the span that contains the step midpoint (constant parameters: one span);

   (b) form the Scharfetter–Gummel coefficients of eq. (5) for each face from $P_j$ (the argument of $B$ is clipped to avoid overflow);

   (c) solve the tridiagonal system of backward Euler (first steps, at $n = 0$ and after each segment edge) or BDF2 (eq. (6)) for $q^{n+1}$;

   (d) set $p^{n+1} = \max(q^{n+1}, 0)$ and $S^{n+1} = \Delta y \sum_j p_j^{n+1}$;

   (e) update $F^{n+1}$ from the outflow through the absorbing face with the same coefficients, plus the mass restored by the clip in (d);

   (f) if a segment lowers the threshold, add the mass above the new threshold to $F$ and remove it from $p$;

   (g) stop when $S <$ the march tolerance and $\tau > 0.3$.

4. Make $S$ monotone (running minimum, clipped to $[0, 1]$), $F$ monotone, and (for exact times) the density $f = \mathrm{d}F/\mathrm{d}\tau$ by differences.

5. Interpolate $S$, $F$ (and $f$) linearly in $\tau$ at each $a_i$, $a_i + \delta$, $q_i$ ($S = 1$, $F = 0$ to the left of the grid, the last value to the right).

6. For each individual compute $m_i$ from eq. (8) (from $F$ where $F(a_i + \delta) < S(a_i)$, else from $S$), and $\ell_i$ from eq. (7), floored at the log floor of Table S1.

7. Return $\ell = \sum_i \ell_i$ (or $-\infty$ if not finite), and, on request, $\nabla_{\log\theta}\ell$ by the reverse sweep of the march.

#### S1.2 The calibrator

Input: ages, event flags, $\delta$ (or exact times), optional window.

1. **Prepare.** Apply the window snap (H, W and W0) and the censoring-tie relabelling; compute $L$, the Kaplan–Meier CV, the grid by the rules of Section 3; compile the value and value-and-gradient programs of Algorithm S1.1 over $z = \log \theta$.

2. **Seed.** Fit the Kaplan–Meier curve deterministically from two starting points; keep the lower residual; for kfix, map the seed to $\kappa_0$ keeping $\beta/(1+\kappa)$.

3. **Maximise.** Run bounded L-BFGS-B from the seed and from the seed with $\varepsilon$ scaled; for H add the Makeham fit and the hazard ladder as starts. Keep the best finite value; if all fail, return the seed with no claims.

4. **Profile.** For each parameter $p$ (not $\kappa$ under kfix; not $h$): obtain nodes by Algorithm S1.3, repair, polish, bisect, and repair again if the polish changed anything.

5. **Re-fit check.** If some node exceeds the reported maximum by more than the half-cut, restart steps 3–4 from the best nodes and from an $\eta$ ladder, redo all profiles, and repeat at most the re-fit limit.

6. **Interval and claim.** For each $p$: interval by Algorithm S1.3, widen by self-consistency over every evaluated point, map the verdict to a claim shape, clip ends to the box.

7. **Identified quantities.** Profile each claimed combination $g(\theta)$ by the same walk with the constraint $\log g(z) = c$, and widen likewise.

8. **Return** $\hat{\theta}$, claims, log-likelihood, grid record and warnings.

#### S1.3 The profile walk and interval

Input: parameter $p$ with maximum-likelihood value $\hat{v}$ and value $\hat{\ell}$; box edges; the constants of Table S1.

1. **Node solve** at value $v$: maximise $\ell$ over the other parameters by bounded L-BFGS-B, warm-started from the previous node. If the result is a degenerate corner ($\rho_\beta$ small, or a free parameter at a box edge), re-solve from the seed's nuisance values and keep the better.

2. **Walk**, on each side: set the step $s = s_0$ decades. Repeat:

   (a) $v' = v \cdot 10^{\pm s}$, snapped to just inside the box edge if it would pass it;

   (b) solve the node, compute $D = 2(\hat{\ell} - \ell_p(v'))$;

   (c) if $D$ rose by more than the jump limit or is not finite: if $s$ is above the minimum, set $s \leftarrow \max(s/3, s_{\min})$ and retry, else record the node and stop (cliff);

   (d) otherwise accept; stop if $D \geq D_{\text{stop}}$, or at the box edge; else $s \leftarrow \min(3s, s_{\max})$ if $D < 1$, or $\min(2s, s_{\max})$ if $D$ rose by less than 0.3 since the last node.

   The side ends after the accepted-node limit or the rejection limit.

3. **Repair** (up to 3 passes): for each node left (right) of the best, if a node further out is higher by more than the repair threshold, re-solve it from that node's solution and keep the result if higher.

4. **Polish**: on each side, take the first node outward with $D \geq$ the cut; re-solve it from fresh starts (the optimum's nuisance values, the seed's, the next node out, the opposite corners of $\kappa$ with $\beta$ rescaled to keep $\beta/(1+\kappa)$, and the points nearest in $p$ among all evaluated); keep a gain above the noise limit; if the node now falls below the cut, move the edge outward (at most the move limit); do the same for the node just inside. Continue the walk once if the edge moves past the last node.

5. **Bisection**: while a crossing bracket (the outermost accepted node and its outer neighbour) is wider than the bisection width, solve a node at its geometric midpoint, from the polish starts and the mean nuisance values of the bracket; at most the bisection limit per side; then re-solve the two bracket nodes from each other's nuisance values and resume if the bracket moved.

6. **Interval**: discard non-finite nodes (fewer than 3 leaves no claim); let $d_k = 2(\max_m \ell_m - \ell_k)$. On each side the edge is the first crossing of $d = 3.84$ outward from the outermost accepted nodes, interpolated linearly in $\sqrt{d}$ against $\log v$ (against $v$ if non-positive). Both edges: *value*; one: *bound* (upper if only the upper edge exists); none: *no claim*.

7. **Widen**: extend the interval to include every evaluated point of the fit with $\ell \geq \ell_{\text{best}} - 1.92$.

#### S1.4 Fixed values

Table S1: Fixed switches, constants and boxes of the calibrator (version 1.0.1). Every name of the family has the same constants; kfix names add the pinned $\kappa_0$ and the combination $\sqrt{\eta}/\varepsilon$.

| Setting | Value | Role |
| --- | --- | --- |
| *Boxes and level* | | |
| $\eta, \beta, \varepsilon$ box | $[10^{-12}, 10^{3}]$ | search box in the time unit of the data |
| $\kappa$ box | $[10^{-3}, 300]$ | search box, in units of the threshold |
| $h$ box | $[10^{-6}, 10]/L$ | H only; floor is the no-hazard limit |
| confidence level | 0.95 | profile interval; deviance cut 3.84, i.e. 1.92 nats |
| $\kappa_0$ (kfix) | 0.001 | recommended pinned value |
| *Grid* | | |
| horizon | $\min(40, \max(2, 1.15\, t_{(n)}/L))$ | in units of $L$; $t_{(n)}$ the last age |
| nominal step | $\max(2 \times 10^{-3}, \tau_{\max}/1200)$ | in units of $L$ |
| recording ceiling | $\delta/(3L)$ | applied when $\delta/L$ is below the nominal step |
| ceiling floor / cells | $3 \times 10^{-4}$ / 1800 | where the ceiling would fall below the floor |
| base cells $N_0$ | 900 | $N = N_0\, 2^k$ |
| $N$ rule target, $q$, cap | 0.2 nats, 0.6, 3600 | $k$ smallest with $E_{900} q^k \leq$ target |
| $N$ rule coefficients | -3.034, 0.428, -0.9 | $\log_{10} E_{900} = A + B \log_{10} n + C \log_{10} \text{CV}$ |
| `DT_RULE` | $k = 80$, scope $\text{CV}_c < 0.05$ | step $\leq \text{CV}/k$ in scope |
| graded early mesh | $10^{-8}$, $\times 1.05$ | first step and growth ratio; after 20 backward Euler steps |
| march tolerance | $S < 10^{-11}$ | together with $\tau > 0.3$ |
| log floor | -700 | lowest log-probability of a term |
| *Maximisation* | | |
| second start | $\varepsilon \times 4$ | the seed with $\varepsilon$ scaled |

| Setting | Value | Role |
| --- | --- | --- |
| L-BFGS-B limits | 1000 / 400 | iterations, maximisation / node; ftol $10^{-13}$, gtol $10^{-6}$ |
| re-fit limit | 3 | basin re-fits per cohort, triggered by a gain above 1.92 nats |
| *Profile walk* | | |
| step: first / largest / smallest | 0.05 / 2 / $10^{-4}$ | decades |
| jump / stop deviance | 4 / 10 | a rise by more than the first rejects a node; the walk stops at the second |
| accepted nodes, rejections | 24, 24 | per side |
| repair threshold | 0.2 nats | node re-solved if a node further out is higher by more |
| polish moves | 12 | per side |
| bisection | 0.3 dex, 6 | bracket width that triggers it; nodes per side |

#### S2 Benchmark tables

Tables in this section summarise the benchmark of Section 7.2. All coverage figures are for closed 95 % intervals, counted over the cohorts with a closed claim of that quantity (the column $n_{\text{closed}}$); Wilson intervals are 95 %. “Bias” is the median signed $\log_{10}$ error of the point estimate and “width” the median closed-interval width in decades, both over the cohorts with a closed claim; “decl.” is the share of the arm’s cohorts for which the method made no claim for that quantity. $\kappa$ is closed on very few cohorts and is listed for completeness.

| Arm | main | bign | sharp | n-ladder | library | reference run | valid in reference run |
| --- | ---: | ---: | ---: | ---: | ---: | ---: | ---: |
| pure | 666 | 22 | 112 | 300 | 1100 | 688 | 688 |
| censor | 218 | 22 | 56 | – | 296 | 240 | 240 |
| hazard | 218 | 22 | 56 | – | 296 | 240 | 142 |
| window | 218 | 22 | 52 | – | 292 | 240 | 240 |
| het | 218 | 22 | 56 | – | 296 | 240 | 142 |
| realfull | 106 | 22 | – | – | 128 | 128 | 92 |
| all | 1644 | 132 | 332 | 300 | 2408 | 1776 | 1544 |

Table S2: Design of library v6: cohorts per arm and group. “Reference run” is the population of the benchmark runs (main and big-$n$ groups); “valid” counts the reference-run cohorts not flagged by the validity audit.

| | $\eta$ | $\beta$ | $\varepsilon$ | $\kappa$ |
|---|---|---|---|---|
| J one-sided | 0.895 | 0.710 | 0.735 | 0.534 |
| H one-sided | 0.966 | 0.980 | 0.955 | 0.969 |
| null closed | 1.000 | 1.000 | 1.000 | 1.000 |

Table S3: Coverage of one-sided bounds (J and H) and of the closed interval of the data-ignoring null prior, pooled over all arms of the reference run (not per arm). The null prior returns the whole search range, so it covers by construction; the information is in the widths and decline rates, not in this row.

Table S4: Closed-interval coverage, bias, width and decline rate by arm, method (J, H) and parameter on the reference run (main and big-$n$ groups, 1,776 cohorts).

| Arm | Meth. | Par. | $n_{\text{closed}}$ | hits | coverage [Wilson 95%] | bias | width | decl. |
|---|---|---|---|---|---|---|---|---|
| pure | J | $\eta$ | 644 | 617 | 0.958 [0.940, 0.971] | +0.05 | 0.45 | 0.000 |
| pure | H | $\eta$ | 623 | 594 | 0.953 [0.934, 0.967] | +0.05 | 0.41 | 0.000 |
| pure | J | $\beta$ | 281 | 272 | 0.968 [0.940, 0.983] | +0.27 | 3.29 | 0.004 |
| pure | H | $\beta$ | 271 | 263 | 0.970 [0.943, 0.985] | +0.28 | 3.31 | 0.054 |
| pure | J | $\varepsilon$ | 654 | 627 | 0.959 [0.941, 0.971] | +0.05 | 0.45 | 0.000 |
| pure | H | $\varepsilon$ | 637 | 609 | 0.956 [0.937, 0.969] | +0.05 | 0.45 | 0.000 |
| pure | J | $\kappa$ | 0 | 0 | – | – | – | 0.919 |
| pure | H | $\kappa$ | 0 | 0 | – | – | – | 0.949 |
| censor | J | $\eta$ | 199 | 194 | 0.975 [0.943, 0.989] | +0.04 | 0.79 | 0.000 |
| censor | H | $\eta$ | 197 | 188 | 0.954 [0.915, 0.976] | +0.04 | 0.79 | 0.000 |
| censor | J | $\beta$ | 41 | 38 | 0.927 [0.806, 0.975] | +0.61 | 3.60 | 0.033 |
| censor | H | $\beta$ | 43 | 39 | 0.907 [0.784, 0.963] | +0.57 | 3.61 | 0.096 |
| censor | J | $\varepsilon$ | 201 | 196 | 0.975 [0.943, 0.989] | +0.05 | 0.96 | 0.000 |
| censor | H | $\varepsilon$ | 188 | 179 | 0.952 [0.912, 0.975] | +0.05 | 0.85 | 0.000 |
| censor | J | $\kappa$ | 0 | 0 | – | – | – | 0.821 |
| censor | H | $\kappa$ | 0 | 0 | – | – | – | 0.883 |
| hazard | J | $\eta$ | 237 | 18 | 0.076 [0.049, 0.117] | +3.17 | 0.56 | 0.000 |
| hazard | H | $\eta$ | 178 | 178 | 1.000 [0.979, 1.000] | +0.03 | 0.82 | 0.000 |
| hazard | J | $\beta$ | 7 | 2 | 0.286 [0.082, 0.641] | +1.65 | 3.29 | 0.042 |
| hazard | H | $\beta$ | 20 | 20 | 1.000 [0.839, 1.000] | +0.42 | 3.80 | 0.271 |
| hazard | J | $\varepsilon$ | 209 | 11 | 0.053 [0.030, 0.092] | +3.98 | 0.38 | 0.000 |
| hazard | H | $\varepsilon$ | 171 | 170 | 0.994 [0.968, 0.999] | +0.05 | 0.99 | 0.004 |
| hazard | J | $\kappa$ | 4 | 0 | 0.000 [0.000, 0.490] | +3.63 | 1.96 | 0.171 |
| hazard | H | $\kappa$ | 0 | 0 | – | – | – | 0.904 |
| window | J | $\eta$ | 235 | 130 | 0.553 [0.489, 0.615] | +0.05 | 0.12 | 0.000 |
| window | H | $\eta$ | 181 | 181 | 1.000 [0.979, 1.000] | +0.04 | 1.11 | 0.000 |
| window | J | $\beta$ | 55 | 48 | 0.873 [0.760, 0.937] | +0.70 | 3.19 | 0.000 |
| window | H | $\beta$ | 17 | 17 | 1.000 [0.816, 1.000] | +0.61 | 4.80 | 0.229 |
| window | J | $\varepsilon$ | 234 | 77 | 0.329 [0.272, 0.392] | +0.15 | 0.17 | 0.000 |
| window | H | $\varepsilon$ | 173 | 173 | 1.000 [0.978, 1.000] | +0.07 | 1.36 | 0.004 |
| window | J | $\kappa$ | 2 | 0 | 0.000 [0.000, 0.658] | +2.82 | 1.79 | 0.800 |
| window | H | $\kappa$ | 0 | 0 | – | – | – | 0.912 |
| het | J | $\eta$ | 233 | 37 | 0.159 [0.117, 0.211] | +0.63 | 0.52 | 0.000 |
| het | H | $\eta$ | 211 | 36 | 0.171 [0.126, 0.227] | +0.47 | 0.44 | 0.004 |
| het | J | $\beta$ | 135 | 13 | 0.096 [0.057, 0.158] | +1.32 | 3.44 | 0.058 |

| Arm | Meth. | Par. | $n_{\text{closed}}$ | hits | coverage [Wilson 95%] | bias | width | decl. |
| --- | --- | --- | --- | --- | --- | --- | --- | --- |
| het | H | $\beta$ | 166 | 24 | 0.145 [0.099, 0.206] | +1.44 | 3.53 | 0.133 |
| het | J | $\varepsilon$ | 230 | 13 | 0.057 [0.033, 0.094] | +1.09 | 0.55 | 0.000 |
| het | H | $\varepsilon$ | 203 | 18 | 0.089 [0.057, 0.136] | +0.85 | 0.50 | 0.000 |
| het | J | $\kappa$ | 0 | 0 | – | – | – | 0.650 |
| het | H | $\kappa$ | 0 | 0 | – | – | – | 0.867 |
| realfull | J | $\eta$ | 123 | 54 | 0.439 [0.354, 0.527] | +1.37 | 0.41 | 0.000 |
| realfull | H | $\eta$ | 87 | 83 | 0.954 [0.888, 0.982] | +0.69 | 2.42 | 0.031 |
| realfull | J | $\beta$ | 53 | 42 | 0.792 [0.665, 0.880] | +0.68 | 3.22 | 0.016 |
| realfull | H | $\beta$ | 26 | 26 | 1.000 [0.871, 1.000] | +0.23 | 3.55 | 0.531 |
| realfull | J | $\varepsilon$ | 112 | 41 | 0.366 [0.283, 0.458] | +1.73 | 0.28 | 0.000 |
| realfull | H | $\varepsilon$ | 63 | 61 | 0.968 [0.891, 0.991] | +0.32 | 1.79 | 0.016 |
| realfull | J | $\kappa$ | 3 | 0 | 0.000 [0.000, 0.561] | +2.28 | 1.63 | 0.750 |
| realfull | H | $\kappa$ | 0 | 0 | – | – | – | 0.844 |

### S3 Release gate and acceptance records

The released calibrator (version 1.0.1) passed two release gates before it became the default, both specified before the records were read. Table S6 summarises them. They are acceptance tests of a software release, not measurements of statistical performance; the performance results are in Sections 7.2–7.5.

**GATE-V6.** Run on the 1,776 reference cohorts of library v6 (main and big-$n$ groups) with the released calibrator, the previous calibrator (v0.3.3) and an uninformative-prior null, in five gates. G1 compares calibration against v0.3.3, per arm and quantity, with a paired two-sided and a one-sided test. G2 uses a truth witness: on informative cohorts, the log-likelihood at the truth minus that at the fitted estimate must not exceed 1.92 nats more often than for v0.3.3. G3 asks that availability and floored accuracy do not lose on the pure arm. G4 is a registry of 16 automatic checks of the benchmark harness itself: 6 passed, 10 warned and 0 failed. The warnings are not failures of the calibrator. Four checks cannot be run against a record that does not carry the profile or the likelihood at the truth, three do not apply to this call and one is not wired; of the others, one flags that 22 of 29 values of $\kappa$ in the library are represented by fewer than twenty distinct manifold points, and one that 1 of 42 strata has fewer than ten cells. G5 re-evaluates the stored estimates and checks the integrity of each record.

Table S6: Release gates of the calibrator version 1.0.1. Verdicts are as written in the stored gate files.

| Gate | What is checked | Result | Verdict |
| --- | --- | --- | --- |
| *GATE-V6, 1,776 cohorts of library v6* | | | |
| G1 | calibration, released against v0.3.3, per arm | no arm loses calibration on any quantity | PASS |
| G2 | truth-witnessed estimate failures, released not above v0.3.3, per arm | 1500 informative cohorts; 0 failures for the released calibrator | PASS |
| G3 | pure arm: availability and floored accuracy | neither loses | PASS |
| G4 | registry of 16 harness checks | 6 passed, 10 warned, 0 failed; publishable, not clean | PASS |
| G5 | stored estimates re-evaluated; record integrity | 0 re-evaluation failures, 0 integrity failures | PASS |
| Overall | G1–G5 | G2 conclusive | PASS |
| *Default-switch gate (spec 003g), strata inside and outside the reference set* | | | |
| PR-1 to PR-5 | witness; coverage against v0.3.3 inside the reference set; coverage outside it against the released calibrator's own inside coverage (margin 0.10); null; predecessor shown failing | 96 verdicts over 41 required strata and rules; 24 cells not covered (no valid informative cohort) | blocked |
| Blocking | 11 entries: 10 coverage failures outside the reference set (PR-3), 1 incomplete stratum (PR-1) | all 11 decided as a stated limit | decided (11 of 11) |

**The default-switch gate.** The gate of the specification that made the released calibrator the default has five pre-registered rules per stratum: PR-1, the truth witness (no valid cohort with $W > 1.92$); PR-2, coverage inside the reference set against v0.3.3; PR-3, coverage outside the reference set, which has no v0.3.3 comparator, against the released calibrator's own coverage on the same arm and quantity inside it (not lower by more than 0.10 at one-sided 95 %); PR-4, intervals narrower than the null's; PR-5, the predecessor shown failing where a defect was being fixed. The stored file holds 96 verdicts and its status is “blocked; decided (11 of 11)”: every blocking entry was referred to the project lead, who accepted each as a stated limit. They are of three kinds. Three strata outside the reference set have only a handful of closed claims (one to three), so PR-3 cannot pass at that sample size whatever the coverage; every closed claim there covered the truth. For $\beta$ in two strata there were too few closed claims to test at all. And in one stratum the failure is a low count that is compatible with equal coverage: for $\eta$ on censored cohorts, 43 of 45 intervals covered the truth against 194 of 199 inside the reference set (lower bound of the difference $-0.102$), a count that has probability 0.31 under exactly equal coverage. One cohort of one stratum is not stored (its job was preempted repeatedly), which is the PR-1 entry. The file also records 5 deviations from the rules, each with the decision that accepted it.

#### S4 Versions

**Components.** Table S7 lists each component of the framework with its released version or commit, where it lives, and whether it is in the planned public release (the `sraging` package at its release tag `v0.1.0`, commit `33213ce`).

Table S7: Components, versions and release status.

| Component | Version / commit | Lives in | In public release |
| --- | --- | --- | --- |
| Likelihood engine (finite-volume Fokker–Planck) | `v0.1.0` (`src/sraging/engine/`) | `sraging` | yes |
| Calibrator $J$, `profile_jax2` | 1.0.1; numerics snapshot `6884fc8`; reference release commit `c855d9a` (tag `mle_profile_jax2-1.0.1`) | `sraging` (port, default); calibration-tester repository (reference) | port: yes; tester: no |
| Calibrator 1.0.0 | numerics snapshot `3bc5775` | `sraging` (frozen port); tester | port: yes; tester: no |
| Variant $H$, `profile_jax2_h` | 1.0.1 (constant external hazard only) | `sraging`; tester | yes (constant hazard; optional window, compared with the frozen calibrator, not re-scored) |
| Variant $W$, `profile_jax2_w` | 1.0.1+w1 (calibrator 1.0.1 with the window on and no hazard; `sraging`'s composition, not a calibrator release) | `sraging` | yes |
| Variants kfix ($\kappa$ pinned; six names) | 1.0.1 | tester only (refused in `sraging`) | no |
| Reference calibrator v0.3.3 | `profile_v033` (bit-identical port) | `sraging` | yes |
| Windowed engine fit $W_0$ | project code | private project repository | no |
| Piecewise (switch) likelihood | `fp_piecewise`, SRK `cb191f5` (plus uncommitted edits) | private SRK repository; engine segments in `sraging` | SRK: no; segments: yes |
| Effect fitters, design effect, permutation tests | project code | private project repositories | no |
| Combination claims | `v0.1.0` (`claims/`) | `sraging` | yes |
| Leverage check | `v0.1.0` (`leverage.py`) | `sraging` | yes |
| Cohort generator | tag `sraging-gen-1` (`bbb1ea4`) | `sraging` | yes |
| Scoring and gates | tester `e137c85`; `scoring/paired.py` | tester (benchmark harness); module in `sraging` | yes |
| Langevin simulator, curve-fit seed | SRK `cb191f5`; sampler branch of `sraging` (not merged) | private SRK; `sraging` branch | no |

**Version bridges.** A study run on an earlier version of a component may cite this paper for the methods if the two versions agree. Table S8 lists the agreements measured between the released components and their earlier versions, on public ITP control cohorts and on the calibrator's reference fits. A study that ran an earlier version reports its own bridge in the same way: it re-evaluates the log-likelihood of its stored best fits, at the stored parameters and with the same data and observation model, under the release, and gives the largest difference per individual. Such study-specific bridges belong to the studies themselves.

Table S8: Measured agreements between versions and engines.

| Bridge | Compared on | Agreement |
| --- | --- | --- |
| Calibrator 1.0.0 against 1.0.1 | 26 ITP control cohorts (re-analysis) | $\hat{\theta}$ identical on 26 of 26; largest log-likelihood difference 0 nats. Interval ends moved for $\eta$ in 7, $\beta$ in 20, $\varepsilon$ in 19 and $\kappa$ in 0 cohorts (mostly box-limited upper ends). |
| Engine against $J$ likelihood at the old estimates (gate V1) | 26 ITP controls, ITP re-analysis | worst difference $4.7 \times 10^{-13}$ nats per individual (tolerance $10^{-6}$). |
| Engine against $J$ likelihood at $J$'s estimates (gate V1) | 17 ITP controls | worst difference $1.4 \times 10^{-8}$ nats per individual. |
| Engine segments against SRK piecewise (gate V2) | 24 evaluations on a start–stop arm, ITP re-analysis | worst difference $1.2 \times 10^{-12}$ nats per individual ($2.2 \times 10^{-10}$ nats absolute). |
| Port against oracle (calibrator 1.0.1) | 7 complete fits | 0 differences. |

#### S5 Released benchmark records

The benchmark of Section 7.2 is released as data, not only as the summaries printed in the paper.

- **Library.** For each of the 2,408 cohorts of library v6: its arm, group, true parameters, sample size, recording resolution, censoring fraction, window and external hazard (`manifest.json`), and the simulated ages with their event flags (one file per cohort).
- **Records.** For each calibrator run of the paper (J and H on the reference cohorts, and J on all groups including the sharp cohorts): one record per cohort with the shape, point and interval of every reported quantity, the diagnostics (grid, time step, optimizer and profile counts, log-likelihood), the CPU and wall-clock time and the host, with the list of each run's cohorts. The $\kappa$-fixed panel of Section 7.3 is released the same way.
- **Reports.** The scoring reports from which the coverage, error and width tables are computed, and the gate records of SI Section S3 (per-arm coverage with Wilson intervals, one-sided coverage, claim shapes and widths).
- **Explorer.** A self-contained HTML page per run, and one for all runs, that lists every cohort with its truth, estimate, interval and hit or miss, filterable by arm, group, sample size and sharpness.
- **The paper's other inputs.** Every other stored file that a number, table or figure of this paper is read from and that is public in this version, so that the paper's scripts and `verify_claims.py` run from the release (`README-DATA.md` in the data record).

The harness that generates the library, runs a calibrator on it and scores the records is released with them, so a new calibrator version can be benchmarked on the same cohorts and compared row by row. The stored acceptance results of `sraging` are released with its tests, in the software record.

#### References
